# The BRCA2 Tower domain is a nucleation scaffold for RAD51 filament assembly on dsDNA

**DOI:** 10.64898/2026.12.17.774790

**Authors:** Patryk Ludzia, De-Sheng Ker, Xue Sun, Vincenzo Mascoli, Luay Joudeh, Carol Robinson, Luca Pellegrini

**Author notes:** Correspondence (P.L.); (L.P.).

## Abstract

The BRCA2 tumour suppressor mediates RAD51 function in DNA double-strand break repair by homologous recombination and protection of nascent DNA from nucleolytic degradation during replication. Although RAD51 loading on ssDNA by the BRC repeats of BRCA2 in recombinational repair is relatively well understood, the role of BRCA2 in replication fork protection remains unclear. Here we show that a BRCA2 protein comprising its DNA-binding domain and adjoined C-terminal sequence (BRCA2^DBDC^) promotes fast and dynamic RAD51 filament assembly. Cryo-EM structures of BRCA2-loaded filaments reveal targeting of RAD51 to the duplex portion of tailed DNA. Crosslinking mass spectrometry and AlphaFold-guided engineering of the BRCA2^DBDC^ protein identifies its Tower domain as a previously-unrecognised interface for RAD51 filament formation. Single-molecule analysis of BRCA2^DBDC^-dependent RAD51 loading on gapped DNA shows subsequent RAD51 occupancy of ssDNA, which is compromised by a Tower domain deletion. Our data suggest that BRCA2 promotes RAD51 filament nucleation on dsDNA as part of its role in replication fork protection.

## Introduction

Homologous recombination (HR) is an error-free pathway essential for genomic stability that repairs DNA double-strand breaks (DSBs) and protects stalled replication forks (Cortez, 2019; Holloman, 2011; Kowalczykowski, 2015; San Filippo et al., 2008; Tye et al., 2021). Central to HR is the RAD51 ATPase, which assembles onto single-stranded (ss) DNA generated by DNA-end resection to form a helical nucleoprotein filament. The filament is responsible for the reactions of homology search and strand exchange that underpin recombinational DNA repair (Filippo et al., 2006). Because uncontrolled RAD51 filament activity can lead to aberrant recombination and genomic instability, filament nucleation is tightly regulated in eukaryotic cells by mediator proteins such as the RAD51 paralogs and the BRCA2 protein (Feng and Jasin, 2017a; Gudmundsdottir and Ashworth, 2006; Kowalczykowski, 2015; Le et al., 2021; Roy et al., 2012; San Filippo et al., 2008).

In humans, BRCA2 serves as a master mediator of RAD51 filament assembly (Jensen et al., 2010; Kowalczykowski, 2015; Roy et al., 2012; San Filippo et al., 2008; Zhao et al., 2017, 2015). Germline mutations in *BRCA2* predispose individuals to breast, ovarian, and other cancers, underscoring the importance of BRCA2’s role in maintaining genome integrity (Gudmundsdottir and Ashworth, 2006; McAllister et al., 2002; Morimatsu et al., 1998; Sharan et al., 1997). Dissecting the molecular basis of this mediator activity has revealed several key functional domains across the 3,418-amino acid BRCA2 protein (Appleby et al., 2023b; Carreira et al., 2009; Davies and Pellegrini, 2007; Esashi et al., 2005; Holloman, 2011; Lo et al., 2003; Pellegrini et al., 2002; Shahid et al., 2014; Shivji et al., 2009; Yang et al., 2002). A large, predominantly disordered central region contains eight conserved BRC repeats that bind monomeric RAD51 and modulate its interaction with DNA (Carreira and Kowalczykowski, 2011; Davies et al., 2001; Pellegrini et al., 2002; Wong et al., 1997). Conversely, the C-terminal region features a folded single-stranded DNA-binding domain (DBD) composed of an alpha helical domain and three oligonucleotide/oligosaccharide-binding fold domains (OB1–3) (Yang et al., 2002). The crystal structure of mouse BRCA2 DBD bound to ssDNA showed that the oligonucleotide-binding site spans a continuous groove bridging OB2 and OB3 (Yang et al., 2002). The ssDNA-binding groove is situated at the foot of the Tower domain, a long helical insertion in OB2 projecting away from the DBD’s globular core and culminating in a helix-turn-helix motif that resembles a double-stranded (ds) DNA-binding fold (Yang et al., 2002). The BRCA2 DBD is followed by an extended, intrinsically-disordered region that comprises the RAD51- and DNA-binding TR2 sequence (Appleby et al., 2023b; Davies et al., 2001; Esashi et al., 2005, 2007; Kwon et al., 2023). Cryo-EM structures of TR2-bound RAD51 filaments have revealed that TR2 targets the interface of two adjacent RAD51 protomers, providing a structural basis for its biochemical ability to stabilise filaments (Appleby et al., 2023b).

We still lack a comprehensive mechanistic model explaining how BRCA2’s engagement with RAD51 and DNA regulates filament assembly in the distinct cellular settings of DSB repair and replication fork protection. A tentative separation of function has emerged, whereby the BRC repeats are responsible for targeting RAD51 to DNA in DSB repair (Carreira et al., 2009; Carreira and Kowalczykowski, 2011; Davies et al., 2001; Pellegrini et al., 2002), whereas the C-terminal TR2 sequence mediates BRCA2’s function in replication fork protection. However, the mechanistic contribution of BRCA2’s conserved C-terminal region to RAD51 filament formation remains poorly understood (Feng and Jasin, 2017b; Lim et al., 2024; Mijic et al., 2017; Rickman et al., 2020; Schlacher et al., 2011). Engineered mini-BRCA2 constructs combining the DBD with one or more BRC repeats stimulate RAD51 filament assembly in vitro (Filippo et al., 2006; Shahid et al., 2014; Siaud et al., 2011; Zhao et al., 2015). However, whether the BRCA2 C-terminal domain possesses autonomous RAD51-loading activity on DNA independently of BRC repeats has not been established. The clinical observation that the BRCA2 DBD is a hotspot for pathogenic missense mutations further highlights the need for understanding the molecular mechanisms underpinning its functional roles (Guidugli et al., 2018; Huang et al., 2026, 2025; Landrum et al., 2014; Siaud et al., 2011).

Here we have investigated the RAD51-loading activity on DNA of BRCA2^DBDC^. Combining electron microscopy, Alphafold modelling, mass-spec proteomics and single-molecule imaging we determine that BRCA2^DBDC^ is able to promote RAD51 filament assembly. We identify the Tower domain as a previously undetected RAD51-binding element that is critical for filament formation and show that BRCA2^DBDC^ directs RAD51 filament nucleation to the duplex portion of tailed DNA substrates. Together, our findings advance the current mechanistic model of BRCA2 in fork protection by showing that BRCA2^DBDC^ targets RAD51 filament formation to the duplex of tailed DNA substrates, such as those present at DNA gaps and reversed replication forks during replicative stress.

## Results

### Characterisation of BRCA2^DBDC^ DNA binding and RAD51 interactions

To investigate the BRCA2-dependent assembly of RAD51 filaments, the BRCA2^DBDC^ protein (amino acids 2471 to 3418), comprising the helical, OB1–3 and Tower domains, together with the intrinsically disordered C-terminal region was co-expressed with its binding partner DSS1 and purified from insect cells (Figure 1A). The purified BRCA2^DBDC^-DSS1 complex was analysed by SDS-PAGE, mass spectrometry and mass photometry, confirming its high purity, homogeneity and the presence of DSS1 (Figure S1, Data S1).

**Figure 1.**
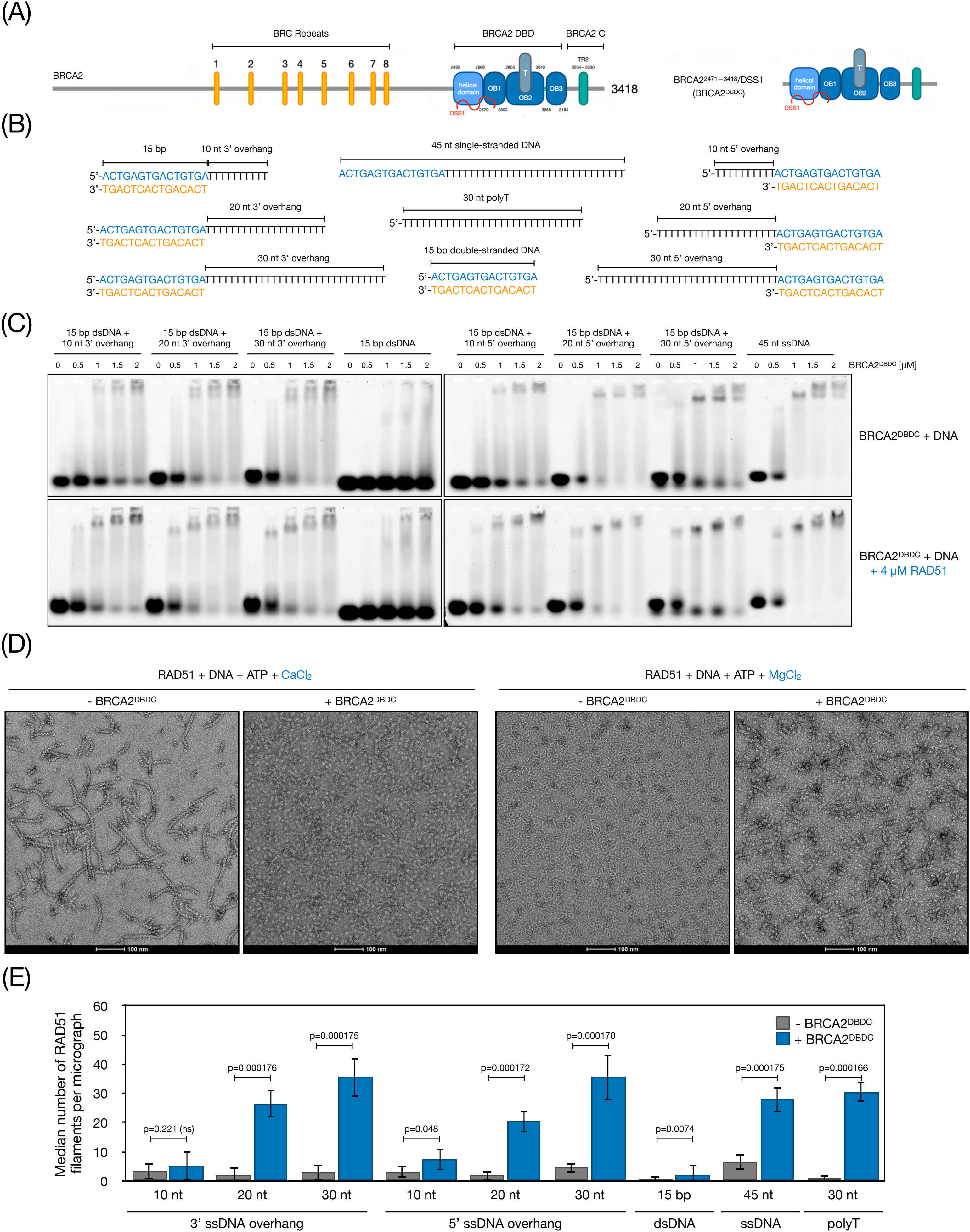
BRCA2^DBDC^ promotes assembly of RAD51 filaments. A. Schematic representation of full-length BRCA2 and the truncated BRCA2 constructs used in this study. BRCA2^DBDC^ comprises the DNA-binding domain (DBD), including the helical domain, OB1, OB2, OB3, and the Tower domain (T), together with the intrinsically disordered C-terminal region (C) containing the TR2 motif. DSS1, shown as a red ribbon, binds the helical domain and OB1. The positions of the eight BRC repeats in full-length BRCA2 are indicated for reference, and residue boundaries of the structured domains are shown. B. Schematic representation of the DNA substrates used in this study. They include tailed DNA molecules comprising a 15 bp double-stranded region with either 3’ or 5’ single-stranded polyT overhang of 10, 20 or 30 nucleotides, a double-stranded 15 bp duplex, a 30 nt polyT and a 45 nt single-stranded DNA. C. Electrophoretic mobility shift assay (EMSA) showing binding of increasing concentrations of BRCA2^DBDC^ (0–2 µM) to the indicated 0.25 µM Alexa Fluor 488-labelled DNA substrates in the absence (top) and presence (bottom) of 4 µM RAD51. Reactions were performed in 25 mM HEPES pH 7.27, 150 mM NaCl, 2 mM ATP, 5 mM MgCl_2_ and 0.5 mM TCEP. Control reactions contained DNA alone (top panel) or DNA with RAD51 (bottom panel). Data shown are representative of at least three independent experiments. D. Negative-stain electron micrographs of 4 µM RAD51 incubated with 0.25 µM 15 bp-30 ssDNA tailed substrate containing a 3’-overhang, 2 mM ATP and either 5 mM CaCl_2_ (left) or 5 mM MgCl_2_ (right), and in the absence or presence of 1 µM BRCA2^DBDC^. Images were acquired on Talos F200X G2 at a nominal magnification 74,000x. Scale bars, 100 nm. Data shown are representative of at least three independent experiments. E. Quantification of RAD51 filaments observed by negative-stain EM on the indicated DNA substrates in the absence (grey) or presence (blue) of 1 µM BRCA2^DBDC^. Filaments were manually counted from 10 micrographs for each condition. P values were calculated using two-sided Mann-Whitney U tests comparing each condition with the -BRCA2^DBDC^ control. Representative micrographs are shown in Figure S4.

To characterise the DNA-binding properties and specificity of the BRCA2^DBDC^ protein, we tested its binding to a panel of fluorescently labelled DNA substrates, including single-stranded (ssDNA), double-stranded (dsDNA) and ds-ss tailed DNA substrates containing 3’ or 5’ single-stranded overhangs ranging from 10 to 30 nucleotides (nt) in length (Figure 1B). Electrophoretic mobility shift assay (EMSA) demonstrated that BRCA2^DBDC^ bound all tailed DNA substrates tested (Figure 1C, top panel). Binding affinity was similar for substrates with 20 nt and 30 nt overhangs but weaker for a 10 nt overhang, pointing to a minimum overhang length required for optimal binding. For the 20 and 30 nt overhang DNA substrates, BRCA2^DBDC^ binding resulted in 2–3 distinct DNA mobility shifts, indicative of the formation of different BRCA2^DBDC^-DNA species. The presence of multiple DNA-bound species is consistent with previous reports (Alvaro-Aranda et al., 2024; Huang et al., 2024; Jensen et al., 2010; Yang et al., 2002). These species may reflect different BRCA2^DBDC^:DNA stoichiometries or alternative modes of BRCA2^DBDC^ engagement with DNA. Negligible binding was observed with dsDNA, indicating that BRCA2^DBDC^ displays a strong preference for DNA substrates containing single-stranded DNA regions.

Addition of RAD51 altered the DNA mobility pattern observed with BRCA2^DBDC^ (Figure 1C, bottom panel): the presence of RAD51 resulted in progressively slower-migrating complexes across the BRCA2^DBDC^ concentration range (0.5–2 µM), consistent with the formation of BRCA2^DBDC^-RAD51-DNA assemblies. Notably, DNA shifts were readily detected at 0.5 µM BRCA2^DBDC^, unlike the case of BRCA2^DBDC^ alone, indicating that RAD51 and BRCA2^DBDC^ exert a reciprocal stabilisation of their interaction with DNA. Furthermore, BRCA2^DBDC^’s binding dependency on longer overhangs was noticeably reduced in the presence of RAD51. Although a high molecular-weight DNA species was also detected with the dsDNA substrate in the presence of RAD51, the majority of the dsDNA remained unbound. These observations indicate that RAD51 enhances complex assembly without substantially altering the BRCA2^DBDC^ specificity for DNA substrates containing single-stranded DNA.

To investigate further the composition of the DNA-bound species observed by EMSA (Figure 1C), reactions containing BRCA2^DBDC^, RAD51 and tailed DNA substrate (15 bp duplex with 30 nt 3’ overhang) were subjected to glycerol gradient sedimentation, alongside control reactions containing either BRCA2^DBDC^-DNA or RAD51-DNA. Fractions collected from the gradient were analysed by SDS-PAGE to monitor protein sedimentation (Figure S2A) and by EMSA to assess the distribution of DNA-containing complexes (Figure S2B).

RAD51 sedimented similarly in the presence and absence of BRCA2^DBDC^, whereas a portion of BRCA2^DBDC^ shifted towards higher molecular weight fractions in the presence of RAD51. This shift suggested the formation of a BRCA2^DBDC^-RAD51 complex; to determine whether these complexes were DNA-bound, individual fractions were analysed by EMSA: notably, fractions 8–10 contained slowly migrating DNA species reminiscent of those previously observed in reactions containing BRCA2^DBDC^, RAD51 and DNA (Figure 1C, lower panel). These high molecular weight DNA species were absent from control reactions containing either BRCA2^DBDC^ or RAD51 alone (Figure S2B). Although BRCA2^DBDC^ alone generated shifted DNA species, these sedimented in earlier fractions of the gradient, indicating that they are smaller than the complexes formed in the presence of both BRCA2^DBDC^ and RAD51. Together with the EMSA, the glycerol sedimentation analysis demonstrates the successful reconstitution of BRCA2^DBDC^-RAD51-DNA assemblies.

### BRCA2^DBDC^ promotes assembly of RAD51 filaments

BRCA2 is known to promote the assembly of RAD51 nucleoprotein filaments. To determine whether the BRCA2^DBDC^ construct (Figure 1A) retains this activity, we first established conditions for RAD51 filament assembly using negative-stain electron microscopy.

RAD51 filaments are commonly reconstituted in vitro in the presence of ssDNA, ATP and divalent cations of calcium or magnesium. Calcium inhibits RAD51 ATPase activity and is known to yield long-lived, conformationally stable presynaptic filaments even in absence of loading mediators (Appleby et al., 2023a; Bugreev and Mazin, 2004). However, use of calcium for filament assembly is not thought to reflect the nuclear environment, where free calcium concentrations are low (∼50–200 nM), whereas free magnesium concentrations are substantially higher (∼0.5–1 mM) (Clapham, 2007; Grubbs, 2002; Romani, 2011). We therefore compared RAD51 assembly in the presence of ds-ss tailed DNA substrate (containing 30nt overhang at 3’ end), ATP and either magnesium or calcium before assessing the effect of BRCA2^DBDC^ (Figure 1D).

RAD51 assembled into long, continuous filaments in the presence of DNA, ATP and calcium (Figure 1D). By contrast, reactions containing magnesium yielded predominantly oligomeric RAD51 species of irregular worm-like conformations and only a small number of shorter filaments (Figure 1D). These oligomers were unlikely to be DNA-bound, as RAD51 formed similar structures in the absence of DNA (Figure S3F) and failed to bind DNA under the same conditions in EMSA (Figure 1C, lower panel).

BRCA2^DBDC^ addition resulted in a striking increase in the number of RAD51 filaments in the presence of magnesium, demonstrating BRCA2^DBDC^-dependent stimulation of RAD51 filament assembly (Figure 1D, E). BRCA2^DBDC^ concurrently reduced the abundance of RAD51 oligomers, suggesting that they were remodelled into filament-competent species. BRCA2^DBDC^ likewise yielded a significantly greater number of RAD51 filaments in the presence of calcium, which were generally shorter than those assembled in the absence of BRCA2^DBDC^ (Figure 1D).

We next examined whether BRCA2^DBDC^-mediated RAD51 filament assembly depended on DNA substrate architecture by repeating the experiments in the presence of ATP and magnesium using the panel of DNA substrates previously characterised by EMSA (Figure 1E, Figure S4). Filaments were subsequently quantified from a series of negative-stain micrographs. Consistent with the binding assays, BRCA2^DBDC^ promoted assembly of RAD51 filaments on substrates containing ssDNA and not on fully double-stranded DNA. Filament formation also depended on ssDNA length: substrates containing 20- or 30-nucleotide overhangs supported robust filament assembly, whereas the 10-nucleotide overhang yielded filament levels comparable to reactions lacking BRCA2^DBDC^.

Together, these results demonstrate that the BRCA2^DBDC^ is able to promote assembly of RAD51 filaments in vitro. Furthermore, BRCA2^DBDC^-dependent RAD51 loading requires the presence of ssDNA and is enhanced by increasing ssDNA overhang length.

### Cryo-EM structures of BRCA2^DBDC^-loaded RAD51 filaments

To investigate the structure of RAD51 filaments assembled in presence of BRCA2^DBDC^, we employed cryo-electron microscopy (cryo-EM). Cryo-EM grids were prepared from samples containing RAD51, sub-stoichiometric amounts of BRCA2^DBDC^ and a DNA substrate comprising a 15 bp double-stranded region and a 30 nt 3’-ssDNA overhang, in the presence of ATP and magnesium. In these buffer conditions, filament assembly is dependent on BRCA2^DBDC^ (Figure 1D, E), indicating that the reconstructed filaments represent the products of BRCA2-mediated RAD51 loading.

Single-particle cryo-EM analysis yielded a 3.2 Å reconstruction of a BRCA2^DBDC^-loaded RAD51 filament (Figure 2A, Figure S5A, Table S1). The filament adopts the familiar architecture reported previously, with adjacent RAD51 protomers arranged in the characteristic ATP-dependent helical assembly. Unexpectedly, whereas the entire double-stranded region of the tailed DNA substrate was coated by RAD51, filament density for ssDNA was limited to only 3 of the 30-nt overhang (Figure 2A, C). When calcium was added to the buffer, single-particle reconstruction yielded a higher-resolution structure at 2.1 Å (Figure 2B, Figure S5B, Table S1), consistent with the stabilising effect of Ca^2+^ on RAD51 filaments. The filament architecture closely resembled that observed in the magnesium buffer, including the observation that the entire double-stranded portion of DNA was bound by RAD51, whereas the filament extended to only 7 of the 30-nt ssDNA overhang (Figure 2B, C). These features of the BRCA2^DBDC^-dependent RAD51 filament seem at variance with the expectation that the filament would assemble predominantly on the single-stranded DNA, based on current models of BRCA2-dependent loading and RAD51’s superior affinity for ss- over dsDNA.

**Figure 2.**
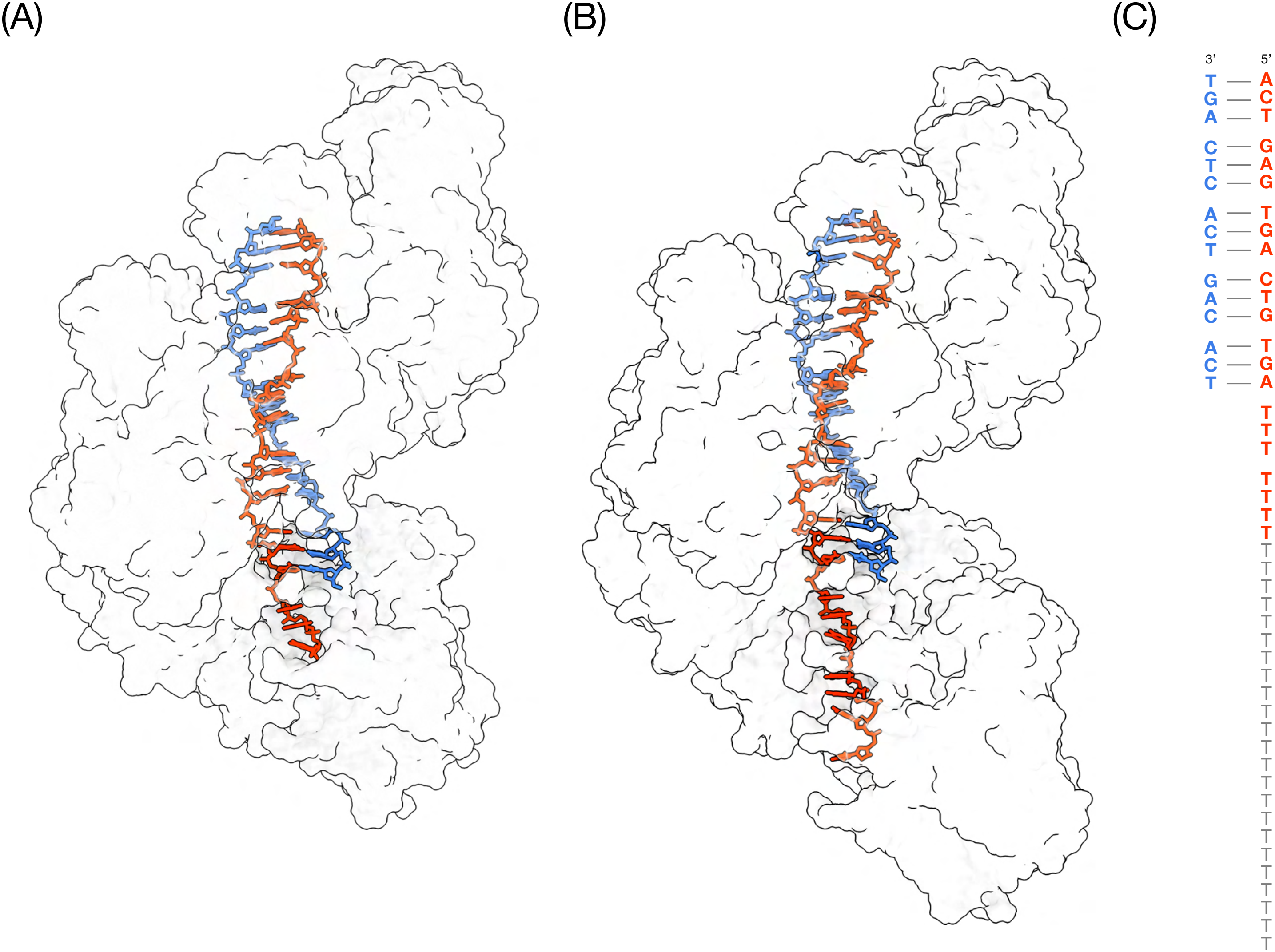
Cryo-EM structures of RAD51 filaments assembled in presence of BRCA2^DBDC^. A. Cryo-EM reconstruction of RAD51 filaments assembled in the presence of BRCA2^DBDC^ purified from insect cells, ATP and MgCl_2_. RAD51 protomers are shown as white surface outlines, with the DNA substrate (15 bp duplex with a 30 nt 3’ overhang) shown as sticks. B. Cryo-EM reconstruction of RAD51 filaments assembled in the presence of BRCA2^DBDC^ purified from human cells, ATP and CaCl_2_. The RAD51 protomers and DNA substrate are represented as in (A). C. Schematic representation of the DNA substrate used for cryo-EM. Nucleotides resolved in the respective reconstructions are highlighted in blue and red, while unresolved nucleotides are shown in grey.

We could not detect density attributable to BRCA2^DBDC^ in the maps, likely due to the transient, dynamic nature of the loading reaction. Recent single-molecule studies of BRCA2-dependent RAD51 filament loading show that BRCA2 dissociated from RAD51 once filament formation is initiated and didn’t form a stable attachment to established filaments (Belan et al., 2023).

### Native mass spectrometry characterisation of BRCA2^DBDC^, RAD51, and DNA

Native mass spectrometry (MS) preserves non-covalent interactions and enables direct analysis of heterogeneous protein assemblies. We therefore employed native MS to identify BRCA2^DBDC^-RAD51-DNA species in the presence of ATP and magnesium, and define their stoichiometry. Samples were reconstituted in ammonium acetate at BRCA2^DBDC^, RAD51 and DNA concentrations of 0.2 μM, 0.4 μM and 25 nM respectively. The tailed ss-ds DNA substrate with a 3’-overhang was used (Figure 3).

**Figure 3.**
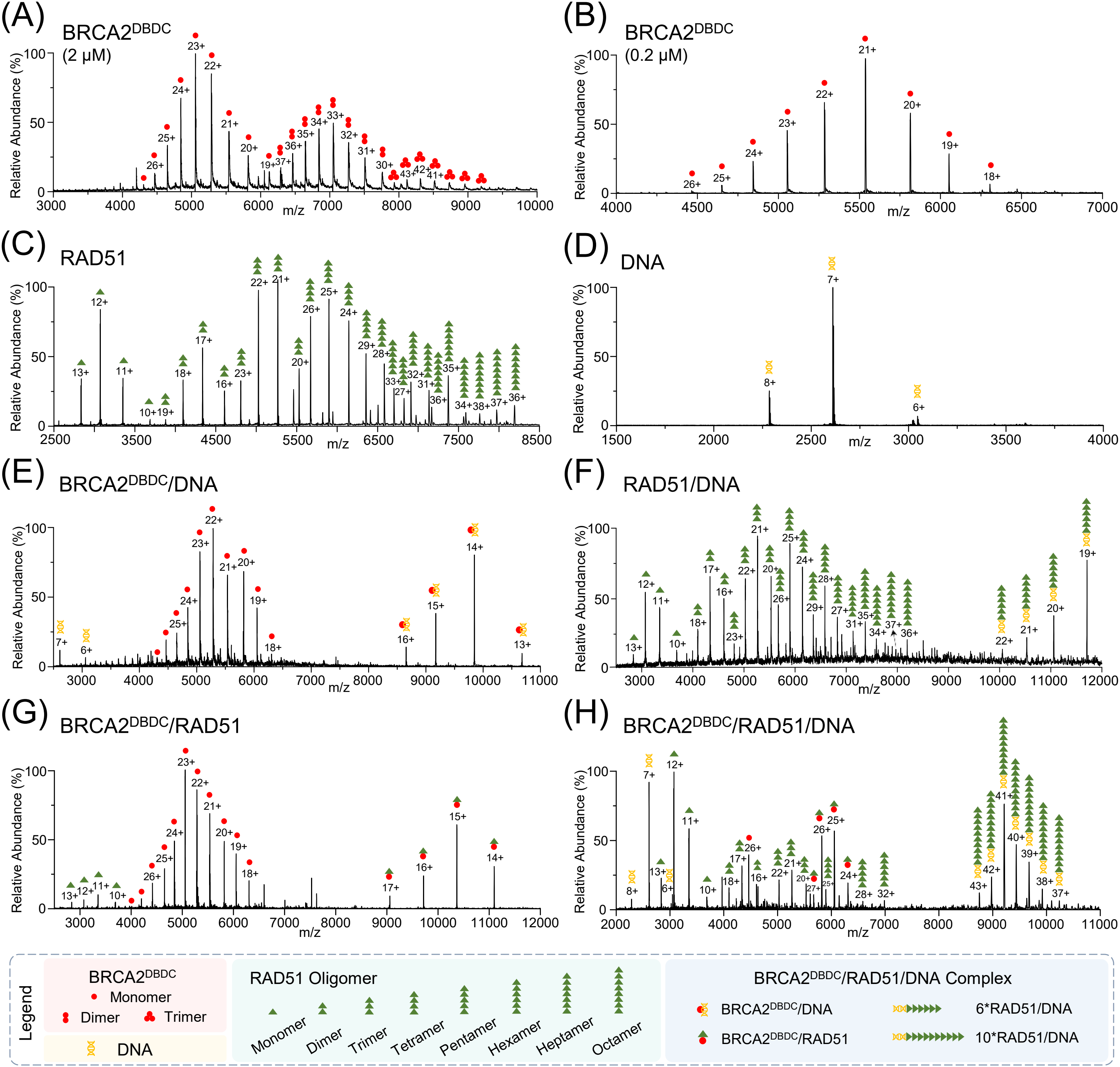
Native mass spectrometry of BRCA2^DBDC^, RAD51 and DNA assemblies. A. 2 μM BRCA2^DBDC^. B. 0.2 μM BRCA2^DBDC^. C. 1 μM RAD51. D. DNA alone. E. BRCA2^DBDC^ and DNA. F. RAD51 and DNA. G. BRCA2^DBDC^ and RAD51. H. BRCA2^DBDC^, RAD51 and DNA. Symbols denote the assigned species and oligomeric states: red circles, BRCA2^DBDC^; green triangles, RAD51; yellow double-helix, DNA; combinations of symbols indicated the corresponding complexes. Charge states are indicated adjacent to the peaks. A minimum of three charge states was required to assign each oligomer.

Individual components were first analysed separately to establish their oligomeric states. 2 µM BRCA2^DBDC^ was predominantly monomeric but also formed dimers and trimers (Figure 3A), whereas 0.2 µM BRCA2^DBDC^ was exclusively monomeric (Figure 3B), indicating concentration-dependent self-association in agreement with previous reports (Le et al., 2020; Reuter et al., 2014; Sánchez etal., 2017; Shahid et al., 2014; Sidhu et al., 2020); the physiological significance of these observations remains unclear as cellular BRCA2 concentrations are estimated to be substantially lower (Paul et al., 2024; Reuter et al., 2014). In the presence of DNA, BRCA2^DBDC^ remained predominantly monomeric or associated with DNA in a 1:1 complex (Figure 3D, E).

Native MS analysis of RAD51 revealed a heterogeneous distribution of oligomeric species ranging from monomers to octamers (Figure 3C). Addition of DNA resulted in only modest changes to the oligomer distribution, although a minor population corresponding to a DNA-bound complex of six RAD51 protomers was detected (Figure 3F). These observations are consistent with the RAD51 species observed by negative-stain EM in the absence of BRCA2^DBDC^ (Figure 1D and Figure S3F).

When BRCA2^DBDC^ was mixed with RAD51 in the absence of DNA, a 1:1 BRCA2^DBDC^-RAD51 complex was detected alongside monomeric BRCA2^DBDC^ and RAD51 (Figure 3G). Addition of DNA to BRCA2^DBDC^ and RAD51 resulted in the appearance of a high-molecular-weight species consistent with RAD51-DNA filaments comprising ten RAD51 protomers (Figure 3H). These filament species were larger and more abundant than those detected in the absence of BRCA2^DBDC^, consistent with the findings of negative-stain EM demonstrating that BRCA2^DBDC^ promotes RAD51 filament assembly (Figure 1D, E; Figure 2A). The absence of shorter filaments with fewer RAD51 protomers suggests that BRCA2^DBDC^-dependent filament assembly is cooperative. Differences in the number of RAD51 protomers assigned by native MS and cryo-EM likely reflect differences in experimental conditions, including protein concentrations and the selection of structurally homogenous particles during cryo-EM reconstruction.

### The Tower and C-terminal domains are critical for BRCA2^DBDC^ loading of RAD51 filaments

To gain insight into the molecular mechanism of BRCA2-dependent RAD51 filament formation, we used AlphaFold3 (Abramson et al., 2024) to model the interaction of BRCA2^DBDC^ with six RAD51 protomers and a ds-ss tailed DNA substrate with a 3’ single-stranded overhang (Figure 4, Data S2).

**Figure 4.**
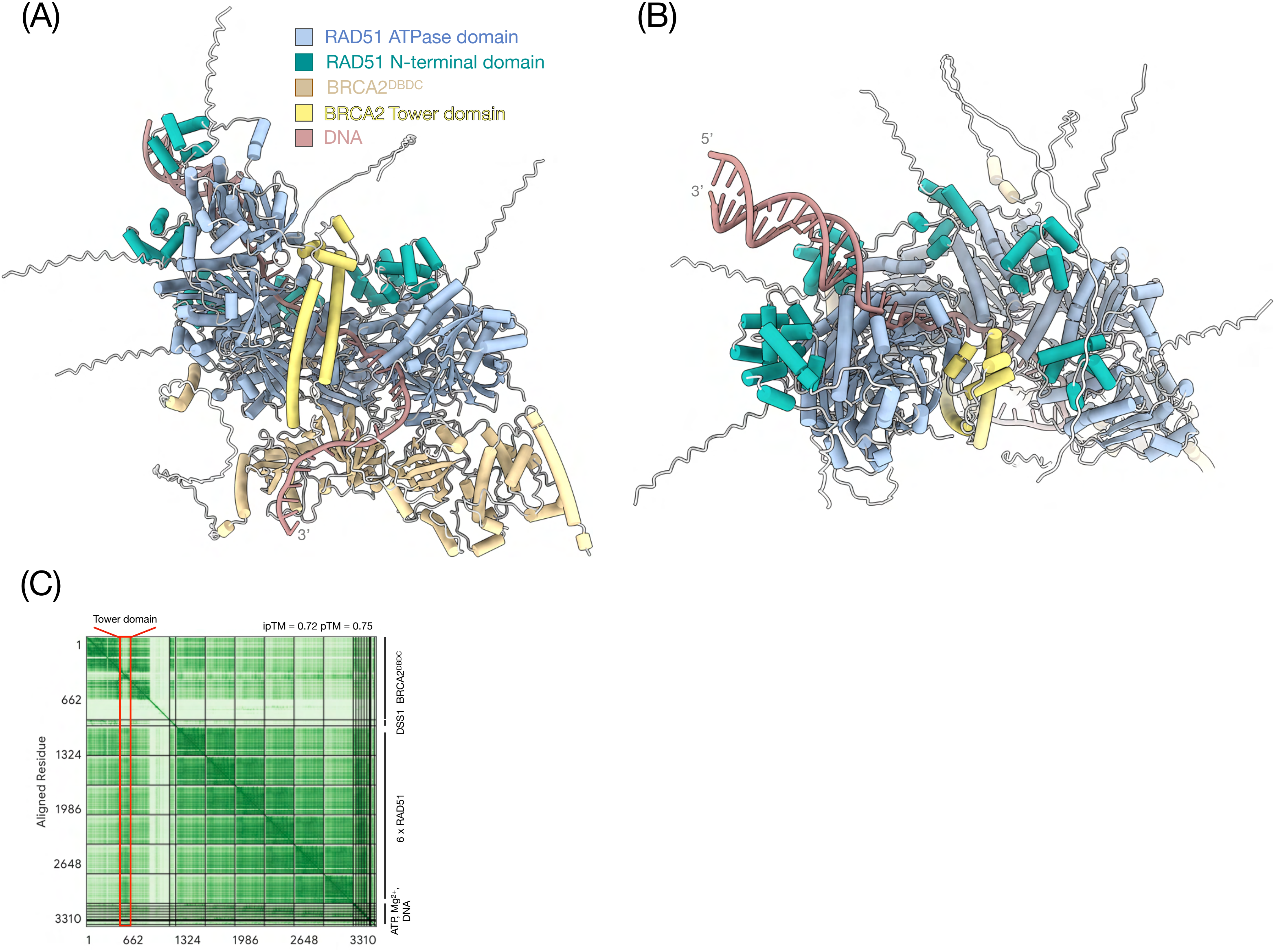
AlphaFold3 model of BRCA2^DBDC^ - RAD51 – DNA complex. A–B. Side (A) and top (B) views of AF3 model of BRCA2^DBDC^ with 6 subunits of RAD51 and ss-ds tailed DNA substrate containing 15 base pairs and 30 nt ssDNA overhang at 3’ end. C. Predicted Aligned Error (PAE) plot for the AlphaFold3 model shown in (A) and (B). Darker regions indicate lower predicted positional error (higher confidence in relative domains positions), while lighter green/white regions indicate higher uncertainty. The area of the plot corresponding to the Tower domain of BRCA2^DBDC^ is marked with a red outline.

In the model, BRCA2^DBDC^ and RAD51 contact the DNA substrate in conformity to their experimentally determined mode of interaction: thus, BRCA2^DBDC^ binds the ssDNA tail of the DNA substrate via its ssDNA-binding groove formed by the juxtaposed OB2 and 3 domains, whilst the 6 RAD51 protomers form a continuous turn of nucleoprotein filament on an adjacent segment of ssDNA immediately 5’ to the BRCA2^DBDC^-binding site (Figure 4A). A striking feature of the model is that the Tower domain fits snugly in the groove of the one-turn filament, contacting multiple RAD51 protomers and in a seemingly ideal position to act as a spool for the nucleation of the helical filament (Figure 4B). The juxtaposition of BRCA2^DBDC^’s ssDNA-binding OB2–3 and Tower domains suggests that BRCA2 would seed the filament at a proximal position to its own binding site on ssDNA.

The AlphaFold3 model predicts that BRCA2 may engage the RAD51 filament through multiple spatially distinct contacts, involving the folded helical and OB domains, the Tower domain and the intrinsically disordered C-terminal region. To validate the model, we employed crosslinking mass spectrometry (XL-MS) to map the molecular interfaces within the complex, using two complementary approaches: the amine-reactive crosslinker BS^3^, which links lysine side chains within an 11.4 Å spacer distance, and the zero-length EDC/Sulfo-NHS crosslinking system, which directly couples lysine ε-amines to neighbouring aspartate or glutamate residues. Crosslinking reactions were performed with or without DNA to determine whether DNA engagement alters the BRCA2^DBDC^-RAD51 interaction interfaces.

Following manual validation of crosslinked peptide spectra, BS^3^ crosslinking identified 22 and 19 intermolecular crosslinks in DNA-free and DNA-bound conditions, respectively, corresponding to 26 unique BRCA2^DBDC^-RAD51 residue pairs (Data S3).

Within BRCA2^DBDC^, BS^3^-derived crosslinks were distributed across multiple regions, including the N-terminal helical domain, OB folds, the Tower domain, and the C-terminal region (Figure 5A, B, Data S3). Notably, the Tower domain contained several crosslinking lysines: K2849, K2853, K2882 and K2958, indicating close proximity to RAD51 within the assembled complex. On RAD51, the majority of crosslinks involved the N-terminal domain, with K40 acting as a prominent interaction hub connecting to ten distinct BRCA2 residues. Additional contacts were observed at K58, K64, K73 and loop 2 region within the ATPase core. This interaction pattern was largely preserved in the presence and absence of DNA, suggesting that DNA binding does not substantially alter the BRCA2^DBDC^-RAD51 interface. Consistent with previous structural studies of the BRCA2^DBD^-DSS1 complex (Yang et al., 2002), BS^3^ also recovered crosslinks between BRCA2 OB1 residues K2715 and K2741 and DSS1 K62, confirming the expected architecture of the OB1-DSS1 heterodimer and validating the crosslinking approach.

**Figure 5.**
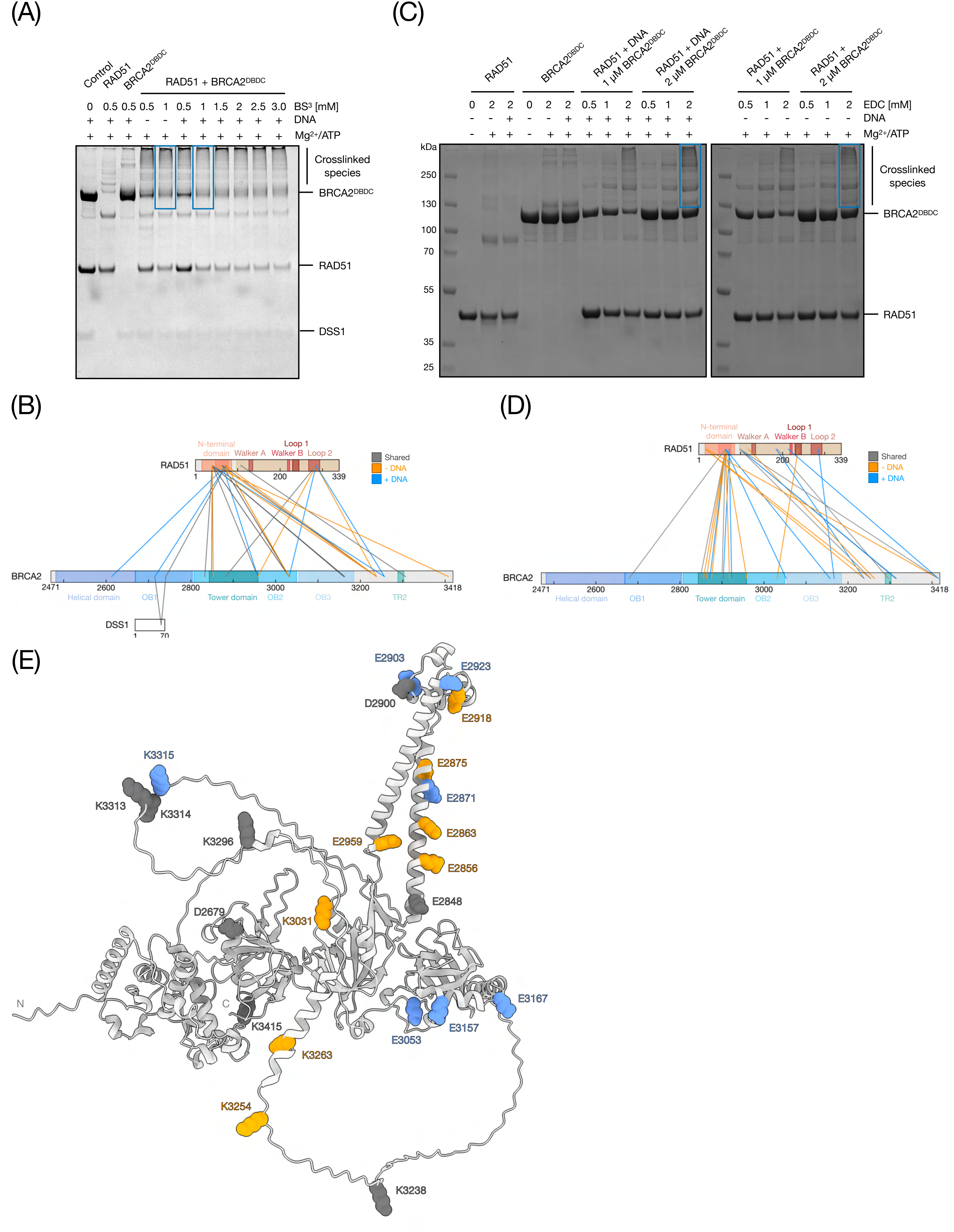
XL-MS mapping of BRCA2^DBDC^ - RAD51 interfaces. A. SDS-PAGE analysis of BS^3^ crosslinking reactions performed with 2 µM BRCA2^DBDC^ and 4 µM RAD51 in the presence and absence of 0.25 µM 15 bp-30 ss tailed, 3’-overhang DNA substrate. Protein bands excised for mass spectrometry analysis are indicated with blue boxes. B. Identified crosslinks between BRCA2^DBDC^, RAD51 and DSS1 following crosslinking with BS^3^. Inter-molecular crosslinks are shown as lines, detected in the presence (blue) and absence (orange) of DNA. Crosslinks detected in both samples are shown as grey lines. A complete list of identified inter- and intra-molecular crosslinks is included in Data S3. C. SDS-PAGE analysis of EDC crosslinking reactions performed with 1 or 2 µM BRCA2^DBDC^ and 4 µM RAD51 in the presence and absence of 0.25 µM 15 bp-30 ss tailed, 3’-overhang DNA substrate. Protein bands excised for downstream mass spectrometry analysis are indicated with blue boxes. D. Identified crosslinks between BRCA2^DBDC^ and RAD51 following crosslinking with 2 mM EDC and 5 mM Sulfo-NHS. Inter-molecular crosslinks are shown as lines, detected in the presence (blue) and absence (orange) of DNA. Crosslinks detected in both samples are shown as grey lines. A complete list of identified inter- and intra-molecular crosslinks is included in Data S3. E. Inter-molecular crosslinks identified with EDC/Sulfo-NHS mapped on the AlphaFold3 model of BRCA2^DBDC^. Side chains of crosslinked residues are shown in spacefill representation and coloured in blue (with DNA), orange (without DNA) and dark grey (present in both samples).

The EDC/Sulfo-NHS dataset further supported the involvement of the BRCA2 Tower domain in RAD51 binding (Figure 5C–E, Data S3). In this analysis, multiple intermolecular crosslinks clustered within the Tower domain, including E2848, E2856, E2863, E2871, E2875, D2900, E2903, E2918 and E2923, together with additional contacts in the C-terminal region and OB folds. On RAD51, EDC crosslinks again predominantly involved the N-terminal domain, with K64 forming the major interaction hub, connecting to eleven BRCA2 residues. Additional contacts were identified within the ATPase core, including E98, E118, D184, D187, E213, E237 and K285. Most interactions were detected under both DNA-free and DNA-bound conditions apart from contacts within the OB3 fold that seemed dependent on presence of the DNA in the sample.

Several crosslinks mapped to previously characterised BRCA2-RAD51 contacts, including interactions between RAD51 residues D184/D187 and BRCA2 residues K3238 and K3296 within the TR2 motif (Appleby et al., 2023b). Recovery of this established interface validates the XL-MS approach and confirms that the canonical C-terminal RAD51-binding site remains engaged in the BRCA2^DBDC^-RAD51 complex. In addition, crosslinks involving K3254, K3263, K3313, K3314, K3315 and K3415 reveal further contacts between RAD51 and the C-terminal disordered region of BRCA2. Beyond these interactions, our data identify an additional interaction surface between the structured BRCA2 DNA-binding domain and the RAD51 N-terminal domain, consistent with AF3 predictions. In particular, the clustering of crosslinks within the BRCA2 Tower domain suggests that this region forms an additional and previously unrecognised RAD51 interaction interface.

The XL-MS data showed that both the structured DNA-binding domain centered on the Tower domain and the intrinsically disordered C-terminal region contact RAD51. To determine the functional significance of these interfaces, we generated two BRCA2^DBDC^ deletion mutants: a Tower domain deletion (Δ2844–2958; ΔTower) and a C-terminal deletion (ΔC) lacking residues 3191–3418, thereby removing the entire intrinsically disordered tail including the TR2 motif (Figure 6A, Figure S6B). Both mutant proteins eluted similarly to wild-type BRCA2^DBDC^ during size-exclusion chromatography (Figure S6A) and retained association with DSS1, as confirmed by LC-MS and mass photometry (Figure S6C–E), indicating that neither deletion disrupted protein folding or complex formation.

**Figure 6.**
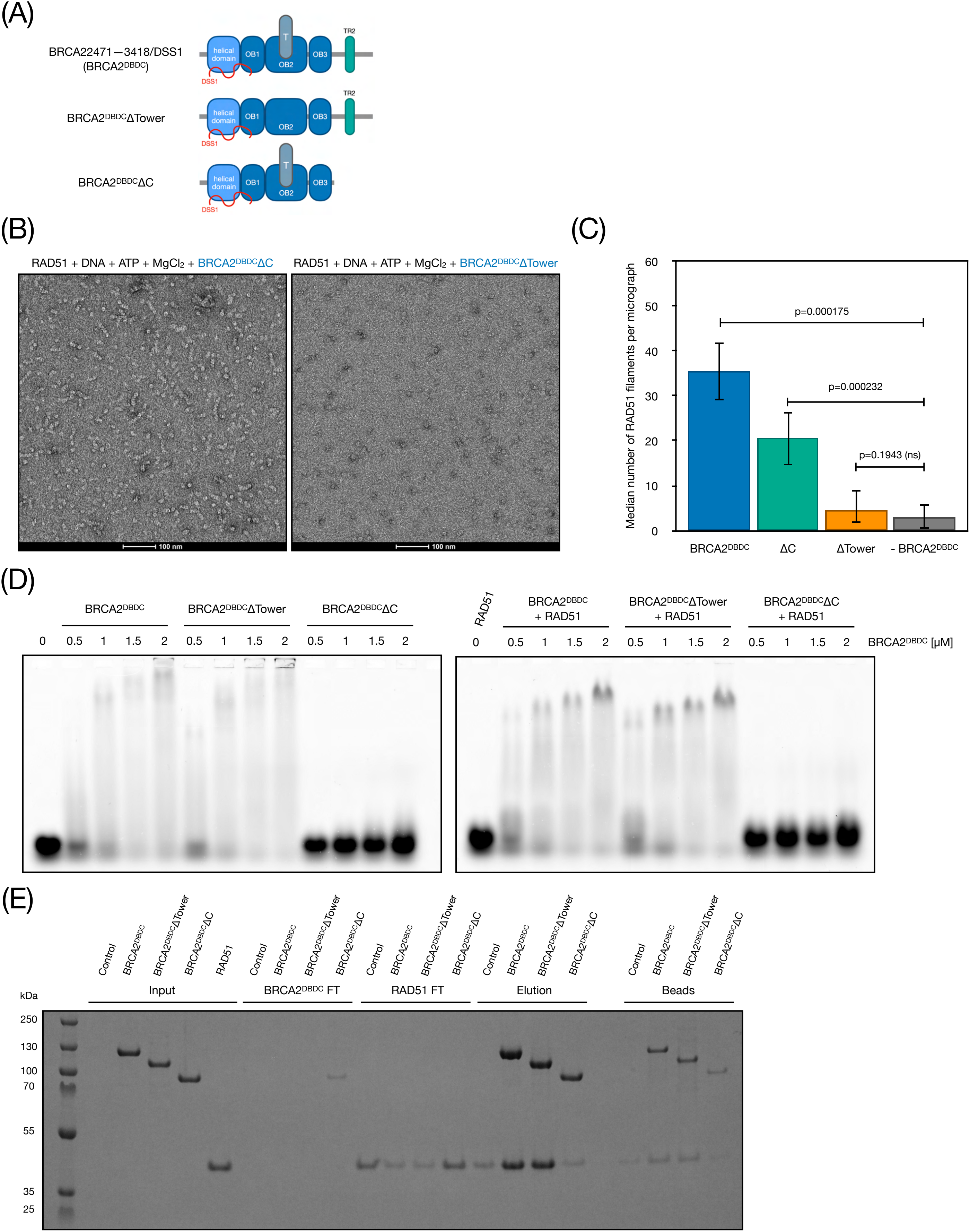
BRCA2 Tower and C-terminal domains are critical for efficient assembly of RAD51 filaments. A. Schematic drawing of wild-type and mutant BRCA2^DBDC^ proteins. Residues 2844–2958 and 3191–3418 were removed from BRCA2^DBDC^ΔTower and BRCA2^DBDC^ΔC, respectively. The Tower domain is labelled (T). DSS1 is depicted as red ribbon. B. Negative-stain electron micrographs of 4 µM RAD51 incubated with 0.25 µM 15 bp-30 ss tailed, 3’-overhang DNA substrate in the presence of BRCA2^DBDC^ΔC (left) and BRCA2^DBDC^ΔTower (right). Reactions were performed in 25 mM HEPES pH 7.27, 150 mM NaCl, 2 mM ATP, 5 mM MgCl_2_ and 0.5 mM TCEP. Images were acquired on Talos F200X G2 at a nominal magnification 74,000x. Scale bars, 100 nm. C. Quantification of RAD51 filaments shown in (B). Filaments were manually quantified from 10 micrographs per experiment. P values were calculated using two-sided Mann-Whitney U tests comparing each condition with the -BRCA2^DBDC^ control. D. Electrophoretic mobility shift assay (EMSA) showing binding of increasing concentrations (0–2 µM) of BRCA2^DBDC^, BRCA2^DBDC^ΔTower and BRCA2^DBDC^ΔC to 0.25 µM Alexa Fluor 488-labelled DNA in the absence (left) and presence (right) of 4 µM RAD51. Reactions were performed in 25 mM HEPES pH 7.27, 150 mM NaCl, 2 mM ATP, 5 mM MgCl_2_ and 0.5 mM TCEP. Control reactions contained DNA alone (top panel) or DNA with RAD51 (bottom panel). E. Pull-down analysis of RAD51 binding to wild-type and mutant BRCA2^DBDC^ proteins. BRCA2^DBDC^ was immobilised on His-tag Dynabeads and incubated with untagged RAD51. Reactions were resolved on SDS-PAGE. Data shown are representative of at least three independent experiments.

Both mutants were tested for their ability to promote RAD51 filament assembly using negative-stain EM (Figure 6B, C). Quantification revealed that deletion of the C-terminal disordered region reduced, but did not abolish, BRCA2^DBDC^-mediated filament assembly (Figure 6B, C). In contrast, removal of the Tower domain resulted in a dramatic reduction in RAD51 filament formation resembling reaction without BRCA2^DBDC^ (Figure 6B, C).

To determine whether these phenotypes reflected defects in substrate binding, DNA binding was assessed by EMSA in absence and presence of RAD51 (Figure 6D). The ΔTower mutant exhibited DNA-binding activity comparable to that of wild-type BRCA2^DBDC^, whereas deletion of the C-terminal disordered region largely abolished formation of stable BRCA2-DNA complexes. The importance of the C-terminal region for BRCA2 DNA binding, particularly a cluster of four basic residues (^3266^KKRR) within the TR2 sequence, was previously reported (Kwon et al., 2023).

RAD51 binding was next examined using a His-tag pull-down assay. Wild-type BRCA2^DBDC^ and the ΔTower mutant recovered comparable amounts of RAD51, whereas deletion of the C-terminal disordered region markedly reduced RAD51 binding (Figure 6E). Thus, the ΔTower mutant retains the ability to bind both DNA and RAD51 yet is severely impaired in promoting filament assembly. Conversely, the ΔC mutant exhibits substantially impaired interactions with both DNA and RAD51 but nevertheless retains considerable filament-loading activity in the negative-stain assay.

The negative-stain EM and binding assays report on endpoint products formed at micromolar protein concentrations. To directly visualise the kinetics of RAD51 loading onto DNA at nanomolar protein concentrations, and to test the contributions of the Tower and C-terminal regions under these conditions, we next employed single-molecule optical trapping coupled with confocal fluorescence microscopy. This approach enabled real-time observation of BRCA2-mediated RAD51 assembly on hybrid DNA substrates containing a defined single-stranded DNA gap (Figure 7A). In agreement with our biochemical experiments, RAD51 alone failed to form detectable nucleoprotein filaments on the hybrid DNA substrate over the timescale of the experiment, whereas addition of BRCA2^DBDC^ resulted in rapid and efficient RAD51 loading onto the single-stranded DNA gap (Figure 7C, D).

**Figure 7.**
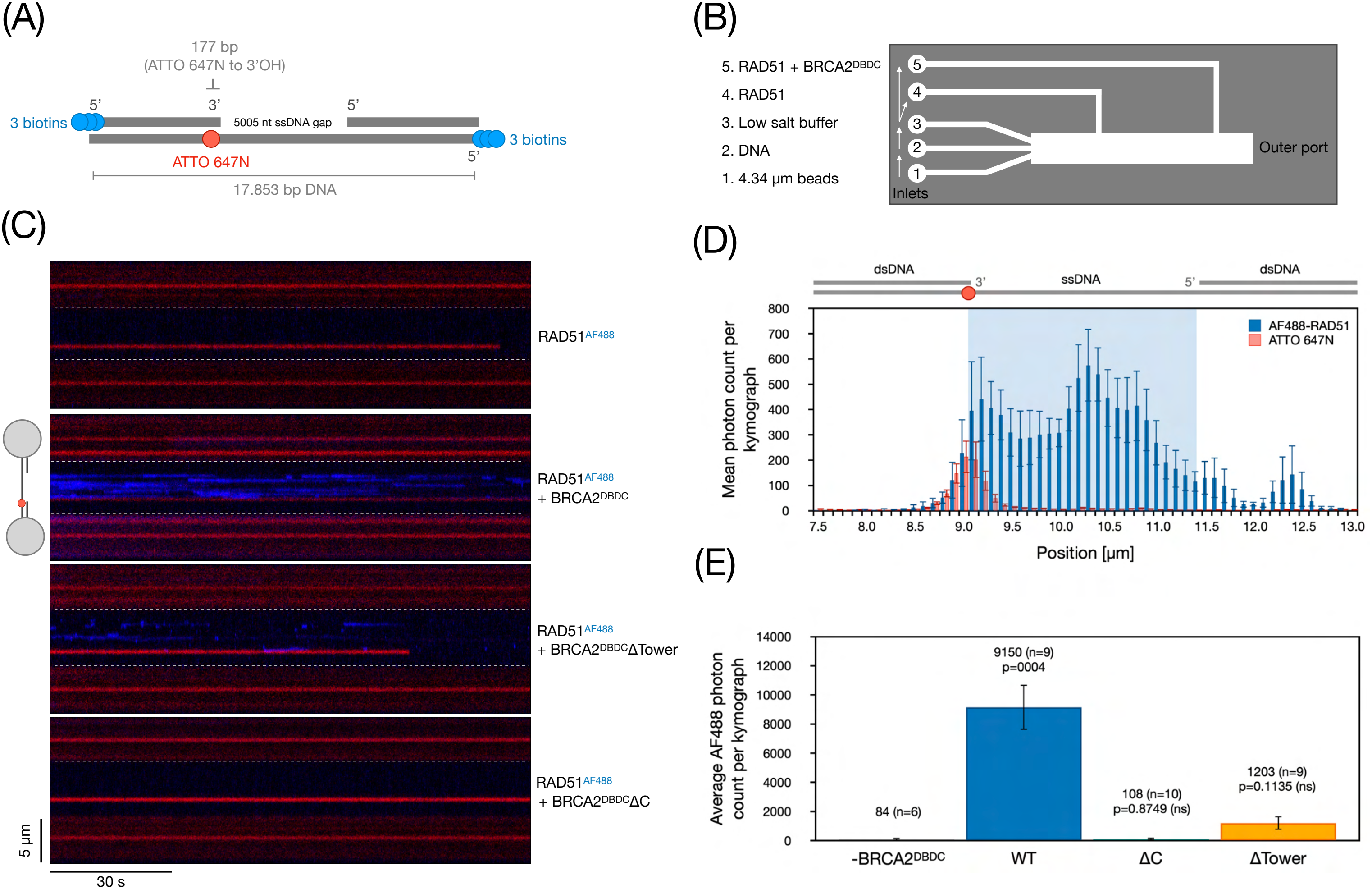
Single-molecule imaging of BRCA2^DBDC^-dependent assembly of RAD51 filaments. A. Schematic of the DNA substrate (LUMICKS, SKU: 00027.2) used for single-molecule experiments; the 17,853 bp construct is initially fully double-stranded, carries three biotins at each end for attachment to streptavidin-coated beads, and contains two nicks on the same strand, 5,005 nt apart. After tethering in the C-Trap, the DNA is stretched into the overstretching regime, which removes the strand segment between the nicks and generates a central 5,005 nt single-stranded gap flanked by dsDNA. An ATTO 647N dye on the dsDNA, 177 bp from the 3′-OH end of the gap, indicates the orientation of the substrate and marks the gap position in confocal images. B. Schematic of the five-channel C-trap microfluidic flow cell used for optical tweezers experiments. Streptavidin-coated beads are captured in channel 1, DNA molecules are tethered in channel 2, overstretched in channel 3 to generate the ssDNA gap, and fluorescently imaged in either channel 4 (RAD51 alone) or channel 5 (RAD51 with BRCA2^DBDC^, WT or mutant). C. Kymographs showing the binding of 25 nM RAD51 (Alexa Fluor 488, blue) to hybrid 17,853 bp DNA with 5 kb ssDNA gap in the presence or absence of 5 nM unlabelled BRCA2^DBDC^, BRCA2^DBDC^ΔTower and BRCA2^DBDC^ΔC. Reactions were imaged in 25 mM HEPES pH 7.27, 150 mM NaCl, 2 mM ATP, 5 mM MgCl_2_, 0.01% NP-40 and 0.5 mM TCEP. D. Mean background-subtracted AF488-RAD51 photon count (blue) and ATTO 647N signal (red) per 0.1 µm position bin along the DNA tether, plotted as a function of position between the beads. The shaded area highlights the ssDNA region, the length of which (2.3 µm) was estimated in Bluelake (LUMICKS) using the freely jointed chain (FJC) model for 5,005-nt ssDNA held at a force of 15 pN. Kymographs were recorded in reactions containing 25 nM AF488-RAD51 and 5 nM BRCA2^DBDC^. Photon counts were extracted from time bin 1 of each kymograph. Kymographs captured in the opposite orientation were mirrored and aligned so that the gap orientation was consistent. Error bars represent the standard error of the mean (SEM) calculated from n=6 independent tethers. E. RAD51 loading on hybrid DNA by wild-type and mutant BRCA2^DBDC^. Bars show the total background-subtracted mean values for AF488-RAD51 photon count per tether. Mean values and the number of independent tethers (n) are indicated below the bars. Error bars represent the standard error of the mean (SEM). P values were calculated using two-sided Mann-Whitney U tests comparing each condition with the -BRCA2^DBDC^ control. No statistically significant difference was found between BRCA2^DBDC^ mutants and -BRCA2^DBDC^ conditions.

Analysis of the BRCA2 mutants further supported distinct functional roles for the two interaction interfaces. Consistent with the negative-stain experiments, the ΔTower mutant was profoundly defective in promoting RAD51 loading onto the single-stranded DNA gap (Figure 7C–E). In contrast to its residual activity detected by negative-stain EM, the ΔC mutant failed to promote detectable RAD51 loading under the single-molecule conditions (Figure 7C, E). One explanation for this difference is the substantially lower BRCA2^DBDC^ concentration used in the single-molecule experiments. At nanomolar BRCA2^DBDC^ concentrations, efficient capture and delivery of RAD51 may depend more strongly on the TR2-containing C-terminal region, whereas the higher micromolar concentrations used in the bulk assays may partially compensate for the reduced affinity through increased collision frequency, allowing transient BRCA2^DBDC^-RAD51 encounters to support filament assembly. Together, these data identify the Tower domain as essential for RAD51 filament nucleation, while the C-terminal region becomes increasingly important for RAD51 recruitment at low BRCA2 concentrations.

### CDK2/cyclin A and CDK2/cyclin E phosphorylate BRCA2^DBDC^

During S and G2 phases, BRCA2 promotes RAD51 filament assembly and thereby supports homologous recombination and replication-fork protection. As cells progress towards mitosis, this activity is downregulated in part through phosphorylation of S3291 by cyclin-dependent kinases (CDKs), which disrupts the interaction between the BRCA2 TR2 motif and RAD51 and promotes RAD51 filament disassembly during the G2/M transition (Ayoub et al., 2009; Esashi et al., 2005).

In addition to S3291, BRCA2 contains several other conserved putative CDK sites (S/TP) within the BRCA2^DBDC^ (Figure S7E). To investigate whether S-phase CDKs can phosphorylate BRCA2, we incubated CDK2/cyclin A (CDK2/A) and CDK2/cyclin E (CDK2/E) with BRCA2^DBDC^ in the presence of ATP and analysed the reactions by PhosTag electrophoresis (Figure 8A, B). Incubation with either CDK2/A or CDK2/E resulted in an almost complete mobility shift of BRCA2^DBDC^, demonstrating efficient phosphorylation by both kinases. We repeated the phosphorylation assay using the BRCA2^DBDC^ ΔTower and ΔC proteins (Figure S7A). The ΔTower mutant was efficiently phosphorylated by CDK2/A, whereas the ΔC mutant showed no detectable phosphorylation. Thus, the majority of the phosphorylation events are located within the C-terminal region or alternatively, this region may contain sequence elements required for efficient recruitment of CDK2/A.

**Figure 8.**
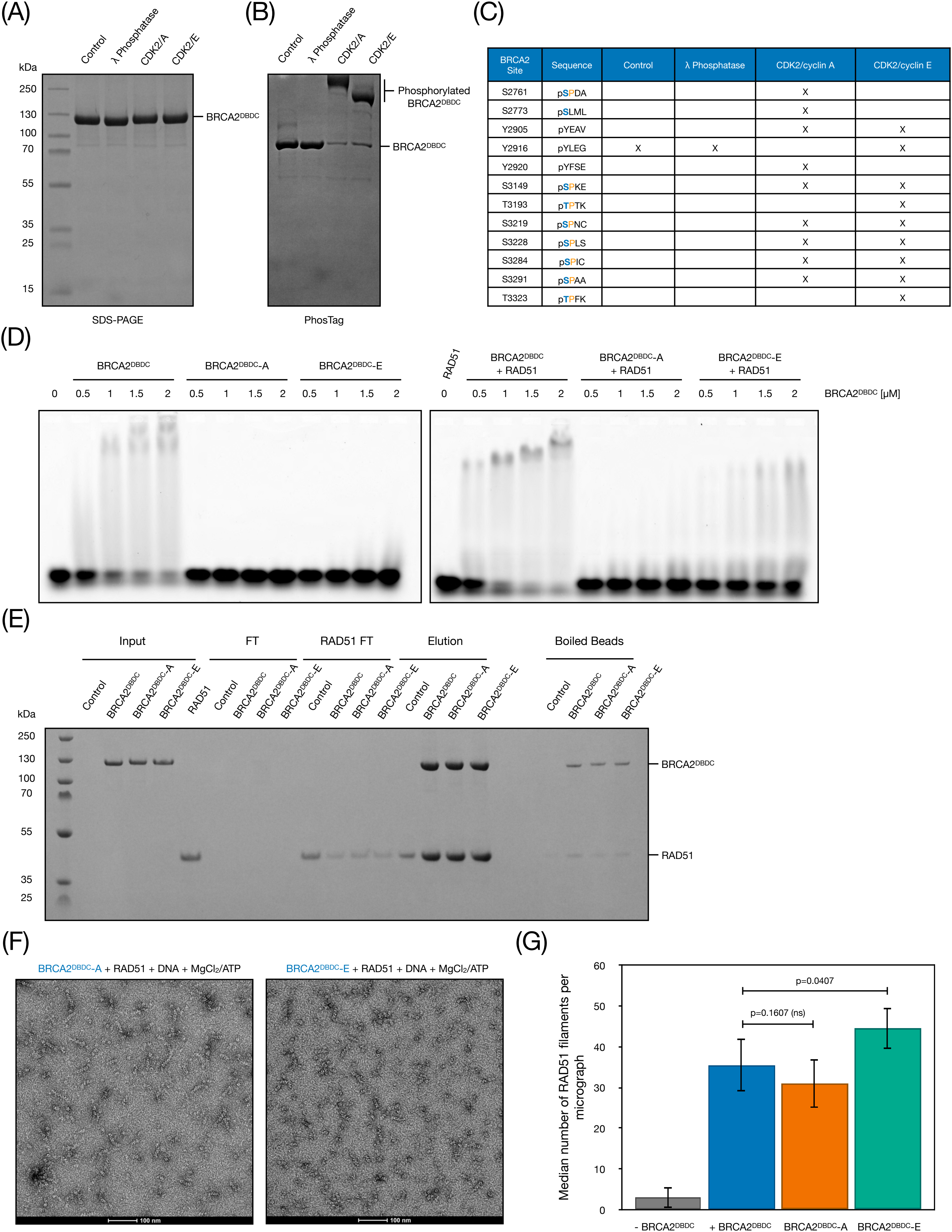
CDK2/cyclin A and CDK2/cyclin E phosphorylate the C-terminal region of BRCA2. A. SDS-PAGE analysis of phosphorylation reactions containing BRCA2^DBDC^ in the absence of kinase (control), following treatment with λ-phosphatase and following incubation with CDK2/A or CDK2/E. BRCA2^DBDC^ was incubated with CDK kinases at a 1:50 molar ratio of kinase to BRCA2^DBDC^. B. PhosTag SDS-PAGE analysis of the reactions shown in (A). BRCA2^DBDC^ incubated with CDK2/A or CDK2/E displays reduced mobility consistent with phosphorylation. C. Phosphorylation sites identified by mass spectrometry in BRCA2^DBDC^ in the absence of kinase (control) and after incubation with λ-phosphatase, CDK2/A or CDK2/E (1:50 molar ratio of kinase to BRCA2^DBDC^). The phosphosites are indicated in the table with X and the consensus sequence (pS/TP) is highlighted in bold. D. Electrophoretic mobility shift assay (EMSA) of DNA binding by increasing concentrations of BRCA2^DBDC^, BRCA2^DBDC^-A or BRCA2^DBDC^-E. Reactions contained 25 mM HEPES pH 7.27, 150 mM NaCl, 2 mM ATP, 5 mM MgCl_2_ and 0.5 mM TCEP. Control reactions contained DNA alone (left panel) or DNA with RAD51 (right panel). E. Pull-down analysis of RAD51 binding to unphosphorylated and CDK2-phosphorylated BRCA2^DBDC^ (BRCA2^DBDC^-A, BRCA2^DBDC^-E). BRCA2^DBDC^ was immobilised on His-tag Dynabeads and incubated with untagged RAD51. F. Negative-stain electron micrographs of RAD51 filament formation on a DNA substrate comprising 15 bp of duplex DNA with a 30 nt 3’ single-stranded overhang in the presence of BRCA2^DBDC^ phosphorylated by CDK2/A (left) and CDK2/E (right). Images were acquired on Talos F200X G2 at a nominal magnification 74,000x. Scale bars, 100 nm. Shown micrographs are representative of at least three independent experiments. G. Quantification of RAD51 filaments observed by negative-stain EM shown in (F). Bars show the median number of RAD51 filaments counted per micrograph, with error bars representing standard deviation. Filament formation was quantified in the absence of BRCA2^DBDC^, in presence of BRCA2^DBDC^, BRCA2^DBDC^-A and BRCA2^DBDC^-E. P values were calculated using two-sided Mann-Whitney U tests comparing phosphorylated BRCA2^DBDC^ with the unphosphorylated BRCA2^DBDC^.

We next used LC-MS/MS analysis with phosphopeptide enrichment to identify the BRCA2^DBDC^ sites phosphorylated by CDK2/A and CDK2/E (Figure 8C, Data S4). Across all samples, 12 manually validated sites were identified; out of these, 8 sites (S2761, S3149, T3193, S3219, S3228, S3284, S3291 and T3323) conform to the CDK consensus sequence (S/TP) and are conserved among vertebrates (Figure S7E). The CDK2/A and CDK2/E sites showed substantial overlap: S3149, S3219, S3228, S3284 and S3291 were phosphorylated by both CDKs, whereas S2761 was phosphorylated specifically by CDK2/A and T3193, T3323 by CDK2/E. Of the consensus CDK sites identified by the phosphoproteomic analysis, only S2761 and S3149 are within the folded OB1 and OB3 domains, respectively, whereas the remaining residues form three clusters within the intrinsically disordered C-terminus comprising S3219/S3228, S3284/S3291 and T3323 (Figure S7D).

To quantify phosphorylation at individual sites, we repeated the mass spectrometry analysis without phosphopeptide enrichment (Figure S7B and S8, Data S5). The analysis broadly reproduced the sites identified in the phosphoenriched dataset, whereas phosphorylation of S2773, Y2916, S3149, T3193 and S3219 were detected only in the enriched dataset.

For each site, we quantified phospho-occupancy as the ratio of the phosphopeptide area to the combined area of the phosphorylated and corresponding unphosphorylated peptide, matching peptide sequence and all non-phosphorylation modifications (Figure S8). CDK2/A showed a clear preference for phosphorylation of S3228, with approximately 55-87% of the corresponding peptides phosphorylated at kinase:BRCA2^DBDC^ ratio of 1:50, compared with less than 8% in the untreated control. S3319 was phosphorylated with comparable efficiency (58%), whilst T3323 showed moderate phosphorylation (up to 44%). In contrast, S3291 and S3284, S3291 doubly phosphorylated peptides remained low under all cyclin A conditions (<13% and <5%, respectively), and the tyrosine sites Y2511, Y2905, Y2920 and Y3203 were unphosphorylated (<0.1%) or only weakly modified (Y3203 up to 13%).

The phosphorylation profile produced by CDK2/E was markedly weaker. Only marginal phosphorylation of S3228 was detected (<1% occupancy at either kinase ratios), whereas S3319-containing peptides yielded the strongest CDK2/E signal (up to 77% occupancy at 1:50 BRCA2^DBDC^: kinase ratio), followed by T3323 (up to 24%). As observed for CDK2/A, little phosphorylation of S3284 or S3291 was detected despite confident identification of these sites following phosphopeptide enrichment.

We next investigated how CDK-dependent phosphorylation affects the biochemical activities of BRCA2. Phosphorylated BRCA2^DBDC^ was purified by incubation with either CDK2/A or CDK2/E after ion-exchange and before size-exclusion chromatography. PhosTag analysis confirmed that the purified BRCA2^DBDC^ samples were extensively phosphorylated (Figure S7C). These proteins were subsequently used to assess DNA-binding, RAD51-binding and RAD51 filament-loading activity.

We first examined DNA binding using EMSA with a tailed DNA substrate containing a 15 bp duplex region and a 30 nt 3’-overhang (Figure 8D). Phosphorylation by either CDK2/A or CDK2/E abolished the ability of BRCA2^DBDC^ to bind DNA. This phenotype resembled closely that of the ΔC mutant, indicating that phosphorylation of the C-terminal region interferes with the DNA-binding activity of BRCA2^DBDC^. We next asked whether phosphorylation affects the interaction between BRCA2^DBDC^ and RAD51. Using the RAD51 pull-down assay established for analysis of the BRCA2 mutants (Figure 8E), we compared non-phosphorylated BRCA2^DBDC^ with BRCA2^DBDC^ phosphorylated by CDK2/A or CDK2/E. In both cases, phosphorylated BRCA2^DBDC^ showed comparable RAD51-binding activity to unphosphorylated BRCA2^DBDC^.

Finally, we examined whether phosphorylation affects the ability of BRCA2^DBDC^ to promote RAD51 filament formation. Negative-stain EM was used to reconstitute RAD51 filament assembly on the tailed DNA substrate in the presence of non-phosphorylated or CDK-phosphorylated BRCA2^DBDC^ (Figure 8F, G). Quantification of the resulting filaments showed that phosphorylation did not abolish BRCA2-dependent filament formation. A small increase in filament number was observed following phosphorylation by CDK2/cyclin E, which reached statistical significance, whereas no significant increase in filament number was observed following phosphorylation by CDK2/cyclin A.

## Discussion

Here, we have provided evidence that a BRCA2 protein comprising its DNA-binding domain and the downstream sequence to its C-terminus is sufficient to promote RAD51 filament assembly. Previous studies demonstrated RAD51-loading activity on DNA using full-length BRCA2 or engineered mini-BRCA2 proteins containing the DNA-binding domain and one or more BRC repeats (Belan et al., 2023; Carreira and Kowalczykowski, 2011; Filippo et al., 2006; Jensen et al., 2010; Kwon et al., 2023; Shahid et al., 2014; Zhao et al., 2015). Our findings extend these observations by identifying an intrinsic RAD51-loading activity within the C-terminal region of BRCA2 that does not rely on the N-terminal region or the BRC repeats. This activity was observed both in bulk assays at micromolar protein concentrations and in real-time single molecule experiments at nanomolar concentrations, where RAD51 alone failed to form detectable filaments on ssDNA.

In the absence of BRCA2, RAD51 predominantly formed worm-like or ring oligomeric assemblies and showed limited ability to generate nucleoprotein filaments. Similar assemblies have previously been observed for RAD51 and related RecA-family recombinases (Baumann and West, 1999; Shivji et al., 2009; Zhao et al., 2018). Whether these RAD51 assemblies have a functional role in filament assembly and exist in cells remains to be established (Chatterjee et al., 2016; Reuter et al., 2014).

An unexpected observation from cryo-EM was that the BRCA2^DBDC^-loaded RAD51 filaments were predominantly associated with the duplex region of the tailed ss-ds DNA substrate, despite the preference of RAD51 for single-stranded DNA. Our observation is consistent with a recent study that visualised RAD51 filaments on tailed DNA capped by the RAD51 paralogue XRCC3 complex (Greenhough et al., 2026). In the structure, RAD51 bound the duplex portion of the DNA substrate, while the XRCC3 complex occupied the ssDNA and engaged the DNA junction.

In our single-molecule experiments on gapped DNA, BRCA2^DBDC^-loaded RAD51 occupied the ssDNA gap (Figure 7D). We note however that the RAD51 signal extends to the ss-ds DNA junctions (Figure 7D) and is therefore compatible with RAD51 binding to a short stretch of duplex DNA adjacent to the junction, although this cannot be safely established because of the limited resolution of the confocal imaging in our C-trap setup. We surmise that following filament nucleation at the duplex side of the ss-ds junction, RAD51 filament growth might progress towards occupancy of the ssDNA gap.

The BRCA2^DBDC^-dependent association of RAD51 with dsDNA on tailed DNA substrates may have implications for the role of RAD51 in protecting nascent DNA during replication stress. The DNA gaps of uncoupled DNA synthesis or the regressed arm of a reversed fork are exposed to nucleolytic degradation in the absence of BRCA1, BRCA2 and other factors involved in replication fork protection (Berti et al., 2020; Feng and Jasin, 2017a; Hashimoto et al., 2010; Kolinjivadi et al., 2017; Schlacher et al., 2012). Recent findings show that RAD51 binding to dsDNA is required for protection of DNA from nucleolytic degradation by nucleases such as MRE11, EXO1 and DNA2 (Halder et al., 2022; Liu et al., 2023; Meyer et al., 2026). The BRCA2-dependent association of RAD51 with dsDNA might prevent nuclease attack to the recessed ends of a gap or a regressed arm. Thus, BRCA2 and RAD51 paralogs might share a common mechanism of nascent DNA protection that relies on RAD51 filament loading on the duplex DNA adjacent to the ss-dsDNA junction.

A major finding of this study is the identification of BRCA2’s Tower domain as a RAD51-interaction interface during filament assembly. The tip of the Tower domain had been considered a DNA-binding element, based on its structural similarity to DNA-binding domains of the bacterial site-specific recombinases and the eukaryotic Myb domain (Yang et al., 2002). The functional importance of the Tower domain is supported by studies showing that its deletion compromises homologous recombination in cells (Siaud et al., 2011), as well as large-scale functional analyses identifying numerous functionally important residues and pathogenic variants within the DNA-binding domain (Guidugli et al., 2018; Huang et al., 2026, 2025). Our data identify the Tower domain as a RAD51 interaction hotspot and show that its deletion severely compromises RAD51 filament assembly. These findings indicate that the Tower domain contributes directly to RAD51 loading rather than engaging DNA. Consistent with this analysis, AlphaFold3 modelling suggests that the Tower domain may act as a spool to seed the RAD51 protomers of a nascent filament.

Several features of the Tower sequence support a role as a structural aid to filament assembly. The Tower domain is near-universal in metazoan BRCA2 proteins, as a vertically inherited element carried inside OB2 rather than an acquired module, and absent outside BRCA2. The size of the Tower domain at about 120 amino acids is highly conserved, in agreement with a size constraint on a structural element evolved to fit within the groove of one filament turn. In contrast, no patch of conserved amino acids suggests a binding surface, beyond a diffuse acidic charge that would attract the basic N-terminal domain of RAD51.

In addition to contacts with the Tower domain, we identified multiple interaction points within the intrinsically disordered C-terminal sequence of BRCA2. These interactions are likely to act cooperatively: whilst the TR2 motif would help co-localise RAD51 and DNA to the BRCA2^DBDC^ to increase efficiency of loading, the Tower domain would act as the scaffold onto which the RAD51 filament is nucleated. Our experiments provide further information on the relative contributions of these interfaces in RAD51 filament assembly. The ΔTower mutant was severely impaired in filament formation in both negative-stain EM and single-molecule fluorescence experiments (Figures 6 and 7). Conversely, the ΔC mutant failed to support efficient RAD51 loading in the single-molecule experiments but retained measurable filament loading activity by negative-stain EM. This difference likely reflects the distinct experimental regimes: at the micromolar concentrations used in the negative-stain EM, the recruitment of RAD51 and DNA to BRCA2^DBDC^ by the TR2 motif might be dispensable, whereas it would become critical at the nanomolar concentrations used in the single-molecule experiments. The single-molecule regime, in which BRCA2 is present at low concentrations, may therefore more closely approximate the cellular context, where BRCA2 levels are estimated to be low (Paul et al., 2024; Reuter et al., 2014).

BRCA2’s CDK phosphorylation at TR2 S3291 impairs RAD51 binding and is predicted to terminate HR before mitosis (Ayoub et al., 2009; Esashi et al., 2005). BRCA2^DBDC^ contains several other putative CDK sites and we show that its C-terminal region is extensively phosphorylated in vitro by CDK2/A and CDK2/E. As a result of CDK2 phosphorylation, BRCA2^DBDC^ was unable to bind DNA but retained RAD51 binding and the ability to promote RAD51 filament formation in vitro. Quantification of BRCA2^DBDC^ phosphorylation showed that S3228, S3319 and T3323 were extensively modified, whereas only a small fraction of TR2 S3291 was phosphorylated. As CDK2/A and CDK2/E are mostly active in S-phase, these findings suggest that BRCA2 undergoes S-phase regulation via CDK phosphorylation of its C-terminus. Further studies will be required to determine the functional impact of S-phase phosphorylation on BRCA2.

## Supplementary Figure Legends

**Figure S1. Biochemical characterisation of BRCA2^DBDC^ purified from insect and human cells**

A. Coomassie Brilliant Blue G-250-stained SDS-PAGE gels of BRCA2^DBDC^ purified from insect (left) and human (right) cells. DSS1, which is highly acidic (predicted pI 3.81), stains poorly with Coomassie and is therefore visible as a faint band.

B. Size exclusion chromatography profiles of BRCA2^DBDC^ purified from insect (top) and human (bottom) cells on Superdex 200 Increase 10/300. Protein absorbance at 280 nm and nucleic acid absorbance at 260 nm are shown as blue and purple traces, respectively.

C. Mass photometry analysis of 20 nM BRCA2^DBDC^ purified from insect (top) and human (bottom) cells. The measured molecular mass of 116 and 119 kDa closely match the theoretical masses of the BRCA2^2471–3418^-6HIS/DSS1 complex (116,179 Da) and BRCA2^2471–3418^/DSS1 (115,488 Da).

D. Intact LC-MS analysis of BRCA2^DBDC^ purified from insect cells. The observed molecular masses of 108,048 Da and 8,183 Da, closely match the theoretical masses of BRCA2^2471-3418–^6HIS (108,033 Da) and DSS1^2–70^ (8,146 Da), respectively.

E. Intact LC-MS analysis of BRCA2^DBDC^ purified from human cells. The observed molecular mass of 107,458 Da and 8,188 Da, closely match the theoretical masses of BRCA2^2471-3418^ (107,210 Da) and DSS1^2–70^ (8,146 Da), respectively.

F. Identification of DSS1 by mass spectrometry (Data S1) from the gel band excised in (A). DSS1 was identified as the top hit, and the lower panel shows the corresponding sequence coverage.

**Figure S2. Glycerol gradient sedimentation analysis of BRCA2^DBDC^, RAD51 and DNA**

A. SDS-PAGE analysis of gradient fractions showing sedimentation profiles of RAD51 with DNA and BRCA2^DBDC^ (top), BRCA2^DBDC^ with DNA (middle) and RAD51 with DNA (bottom). 4 µM RAD51, 2 µM BRCA2^DBDC^ and 0.25 µM Alexa Fluor 488-labelled DNA (15 bp duplex with a 30 nt 3’ overhang) were applied on the top of the gradient. Fractions 8–10, highlighted in blue indicate fractions where BRCA2^DBDC^ and RAD51 co-sediment. The same fractions showed DNA shifts in (B).

B. EMSA analysis of fractions shown in (A). Alexa Fluor 488-labelled DNA was visualised using a Typhoon FLA9000 scanner (473 nm excitation).

**Figure S3. RAD51 structure depends on buffer composition**

Representative negative-stain micrographs of 4 µM RAD51 in 25 mM HEPES pH 7.27, 150 mM NaCl and 0.5 mM TCEP (A) and RAD51 supplemented with 0.25 µM DNA (15 bp duplex with a 30 nt 3’ overhang) (B), 2 mM ATP (C), 5 mM MgCl_2_ (D), 5 mM CaCl_2_ (E), 5 mM MgCl_2_ and 2 mM ATP (F) and 5 mM CaCl_2_ and 2 mM ATP (G). Representative micrograph of BRCA2^DBDC^ in 25 mM HEPES pH 7.27, 150 mM NaCl, 5 mM MgCl_2_, 2 mM ATP and 0.5 mM TCEP is shown in panel (H). Images were acquired on Talos F200X G2 at a nominal magnification 74,000x. Scale bar 100 nm.

**Figure S4. BRCA2^DBDC^ promotes assembly of RAD51 filaments**

Representative negative-stain micrographs of 4 µM RAD51 supplemented with 0.25 µM of the indicated DNA substrates (Figure 1B) in absence (top panels) and presence (bottom panels) of 1 µM BRCA2^DBDC^. All reactions were prepared in 25 mM HEPES pH 7.27, 150 mM NaCl, 2 mM ATP, 5 mM MgCl_2_ and 0.5 mM TCEP. Images were acquired on Talos F200X G2 at a nominal magnification 74,000x and are representative of at least three independent replicates. Scale bar 100 nm.

**Figure S5. Cryo-EM processing workflow for Krios datasets**

Cryo-EM processing workflow for datasets collected on BRCA2^DBDC^, RAD51, DNA (15 bp duplex with a 30 nt 3’ overhang) and ATP in presence of MgCl_2_ (A) and CaCl_2_ (B). The asterisk in (A) denotes the ab-initio model generated from the calcium dataset (B) that was used as the initial model for refinement of the magnesium dataset. Fourier shell correlations (FSC) curves with 0.143 threshold line, plot of relative signal versus viewing direction, together with a 3D scatter plot of particle orientations are shown below each workflow.

**Figure S6. Biochemical characterisation of BRCA2^DBDC^ΔTower and BRCA2^DBDC^ΔC**

A. Size exclusion chromatography profiles of purified BRCA2^DBDC^ (blue), BRCA2^DBDC^ Δ Tower (orange) and BRCA2^DBDC^ΔC (green) on Superdex 200 Increase 10/300 GL in 25 mM HEPES pH 7.27, 150 mM NaCl and 0.5 mM TCEP. Protein absorbance at 280 nm and nucleic acid absorbance at 260 nm are shown as solid and dotted traces, respectively. BRCA2^DBDC^ and BRCA2^DBDC^ΔTower peaks overlap. BRCA2^DBDC^ΔC elutes later than BRCA2^DBDC^ as expected after deletion of the C-terminal tail (∼25 kDa).

B. Coomassie Brilliant Blue G-250-stained SDS-PAGE gel of purified BRCA2^DBDC^, BRCA2^DBDC^Δ Tower and BRCA2^DBDC^ΔC.

C. Intact LC-MS analysis of purified BRCA2^DBDC^ΔTower. The observed molecular masses of 94,520 Da and 8,188 Da, closely match the theoretical masses of BRCA2^DBDC^ΔTower–6HIS (94,524 Da) and DSS1^2–70^ (8,146 Da), respectively.

D. Intact LC-MS analysis of purified BRCA2^DBDC^ΔC. The observed molecular masses of 82,779 Da and 8,185 Da, closely match the theoretical masses of BRCA2^DBDC^ΔC–6HIS (82,759 Da) and DSS1^2–70^ (8,146 Da), respectively.

E. Mass photometry analysis of purified BRCA2^DBDC^ (blue), BRCA2^DBDC^ Δ Tower (orange) and BRCA2^DBDC^ΔC (green) at 20 nM. The measured molecular masses of 116 kDa (BRCA2^DBDC^; 116,179 Da), 103 kDa (BRCA2^DBDC^ΔTower; 102,670 Da) and 93 kDa (BRCA2^DBDC^ΔC; 90,905 Da) are consistent with the theoretical mass values of BRCA2 fragments complexed with DSS1.

**Figure S7. CDK2/cyclin A and CDK2/cyclin E phosphorylate the C-terminal region of BRCA2**

A. PhosTag SDS-PAGE analysis of in vitro phosphorylation reactions containing BRCA2^DBDC^Δ Tower and BRCA2^DBDC^ΔC in absence of kinase (control) and following incubation with either λ-phosphatase or CDK2/cyclin A complex. The CDK2/cyclin A complex was mixed with BRCA2^DBDC^ at molar ratios of 1:200, 1:100 and 1:50.

B. PhosTag SDS-PAGE analysis of in vitro phosphorylation reactions containing BRCA2^DBDC^ in the absence of kinase (control) and following treatment with λ-phosphatase, CDK2/cyclin A or CDK2/cyclin E complexes. CDK2 complexes were mixed with BRCA2^DBDC^ at molar ratios of 1:400, 1:200, 1:150, 1:100 and 1:50. Phosphorylated peptides identified by mass spectrometry are listed in Figure S8 and Data S5.

C. PhosTag SDS-PAGE analysis of the purified BRCA2^DBDC^ that was phosphorylated by either CDK2/cyclin A or CDK2/cyclin E. The purified phosphorylated complexes were used in RAD51 pull-down assay, EMSA and negative-stain EM shown in Figure 8.

D. Phosphosites identified using mass spectrometry (Figure 8C, Data S4) are mapped on the AlphaFold3 model of BRCA2^2471–3418^ (light grey) in complex with DSS1 (dark grey). Side chains of phosphorylated residues are shown as spacefill representation and coloured in blue (CDK pS/TP sites) and red (non-CDK sites). Apart from S2761 and S3149 located on OB1 and OB3 domains, respectively, all CDK sites are located on the C-terminal disordered tail. Sites S3219, S3228, S3319 and T3323 that were identified as most abundant in our quantification analysis (Figure S8) are labelled in bold blue.

E. Multiple sequence alignment of the C-terminal region of BRCA2 from human and eight other vertebrate species. Protein sequences were retrieved from UniProt (The UniProt Consortium et al., 2025), aligned using MAFFT and visualised in Jalview (Waterhouse et al., 2009). The identified phosphosites are indicated above the alignment with arrows. Species are shown using common names: Human (Homo sapiens), Cat (Felis catus), Rat (Rattus norvegicus), Mouse (Mus musculus), Cow (Bos taurus), Whale (Balaenoptera musculus), Chicken (Gallus gallus), Frog (Xenopus tropicalis) and Fish (Danio rerio). Residue numbering at the alignment boundaries corresponds to the position in each respective BRCA2 protein sequence.

**Figure S8. Quantification of BRCA2 phosphosites identified by mass spectrometry**

BRCA2^DBDC^ was incubated with CDK2/A or CDK2/E complexes at CDK2:BRCA2^DBDC^ molar ratios of 1:50 and 1:200. A control sample (without kinase treatment) was analysed in parallel. Phosphorylation sites were identified by mass spectrometry, and only manually validated phosphopeptides were included in the analysis. The relative abundance of each phosphopeptide, shown as horizontal bars, was calculated as the phosphopeptide area divided by summed areas of phosphopeptide and corresponding unphosphorylated peptide. Detected peptide sequences are shown on the left, with identified post-translational modifications indicated above the corresponding residues. Y/S/T residues highlighted in blue indicate phosphorylation sites. Grey, light blue, dark blue, light orange and dark orange bars represent the control, CDK2/cyclin A at 1:200, CDK2/A at 1:50, CDK2/E at 1:200 and CDK2/E at 1:50 molar ratios, respectively.

**Table S1. Cryo-EM data collection parameters and refinement statistics**

**Table S2. Oligonucleotides for cloning and biochemistry**

**Data S1. Mass spectrometry identification of DSS1 from purified BRCA2^DBDC^**

**Data S2. AlphaFold3 model of BRCA2^DBDC^-RAD51-DNA**

**Data S3. Crosslinking mass spectrometry results**

**Data S4. Mass spectrometry results for BRCA2^DBDC^ phosphorylated with CDK2/cyclin A and CDK2/cyclin E (phosphoenrichment)**

**Data S5. Mass spectrometry results for BRCA2^DBDC^ phosphorylated with CDK2/A and CDK2/E**

## Material and Methods

### Cloning

For insect cell expression, BRCA2 2471–3418 and DSS1 were amplified from synthetic genes codon optimised for *Spodoptera frugiperda* (Sf9) (Table S2) and cloned into the pLIB expression vector (Weissmann et al., 2016). BRCA2 fragment was cloned into pLIB vector that contained already cloned C-terminal 6HIS tag.

For mammalian expression, human BRCA2 2471–3418 coding sequence was PCR-amplified from a cDNA library and cloned into a pcDNA3.1 expression vector (Thermo Fisher Scientific) containing an N-terminal SS-SUMO tag. DSS1 was amplified from the synthetic gene codon optimised for *Spodoptera frugiperda* (Sf9) and cloned into pcDNA3.1 expression vector.

BRCA2 deletion mutants were generated using PCR amplification of the pLIB-BRCA2 2471–3418-6HIS plasmid using primers designed to remove either Tower domain (2844–2958) or the C-terminal region (3191–3418).

RAD51 C319S was generated by overlap-extension PCR site-directed mutagenesis using the pMBP4-RAD51 expression vector (Brouwer et al., 2018).

GST-CDK2 was cloned into pGEX6 vector, while cyclin A and cyclin E were cloned into pET-Duet1.

Primer and synthesised gene sequences used for cloning are reported in Table S2.

### Cell Culture

Spodoptera frugiperda (Sf9) cells were cultured in SFM-II media (Gibco) at 27°C with shaking (140 rpm).

Expi293 cells were cultured in Expi293 Expression Medium (Gibco) at 37°C in a humidified incubator with 5% CO₂ and shaking (120 rpm).

### Protein Expression and Purification

#### Expression and purification of BRCA2^2471–3418^–DSS1 and BRCA2 mutants from insect cells

Sf9 cells (1 l at 1 x 10^6^ cells/ml) were cultured in SFM-III medium (Gibco), divided equally between two 2.5 l flasks, and co-infected with 5 ml of P3 BRCA2^2471–3418^-6HIS baculovirus and 5 ml of P3 DSS1 baculovirus per flask. Cells were incubated for 72 h at 27°C before harvesting by centrifugation at 500 × g for 15 min at 4°C. Cell pellets were washed once with 50 ml phosphate-buffered saline (PBS) and collected by centrifugation.

Cell pellets were resuspended in 40 ml of lysis buffer containing 25 mM HEPES pH 7.27, 250 mM NaCl, 20 mM imidazole, 10% (v/v) glycerol, 0.1% NP-40, 5 mM MgCl_2_, 2 mM ATP and 0.5 mM TCEP, supplemented with 1 mM PMSF, 1 μM pepstatin A, one EDTA-free protease inhibitor tablet (Roche, Cat: 11873580001), and 10 μl SuperNuclease (500 U/μl, SinoBiological, Cat: SSNP01). Cells were lysed on ice by sonication using a VCX130 sonicator (Sonics Vibra-Cell) for 6 min of pulse at 60% amplitude (2 s pulse, 5 s pause). Lysates were clarified by centrifugation at 37,565 x g for 30 min at 4°C. The clarified lysate (40 ml) was diluted with 60 ml of IMAC buffer A (25 mM HEPES pH 8.0, 250 mM NaCl, 20 mM imidazole, 0.5 mM TCEP, 1 mM PMSF), filtered through a 0.8 μm syringe filter, and loaded onto a 5 ml HisTrap HP column (Cytiva) pre-equilibrated with IMAC buffer A at a flow rate of 1 ml/min. The column was washed with 10 column volumes (CV) of IMAC buffer A, and bound proteins were eluted using a linear 0–80% gradient of IMAC buffer B (25 mM HEPES pH 8.0, 250 mM NaCl, 500 mM imidazole, 0.5 mM TCEP, 1 mM PMSF) over 20 CV. Fractions containing the BRCA2^2471-3418^/DSS1 complex were pooled and diluted with 25 mM HEPES pH 7.27 to a final NaCl concentration of 50 mM. Sample was clarified by filtration through a 0.22 μm syringe filter before loading onto a 6 ml RESOURCE Q column (Cytiva) pre-equilibrated with IEX buffer A (25 mM HEPES pH 7.27, 50 mM NaCl, 0.5 mM TCEP) at 3 ml/min. Proteins were eluted using a linear 0–80% gradient of IEX buffer B (25 mM HEPES, pH 7.27, 1 M NaCl, 0.5 mM TCEP) over 15 CV. Fractions containing the BRCA2^2471-3418^/DSS1 complex were pooled and concentrated using a 15 ml Amicon Ultra 30 kDa concentrator (Millipore). The concentrated sample was clarified by centrifugation at 15,000 × g for 10 min before loading onto a Superdex 200 Increase 10/300 GL column (Cytiva) equilibrated in 25 mM HEPES pH 7.27, 150 mM NaCl, and 0.5 mM TCEP. Size-exclusion chromatography was performed at a flow rate of 0.5 ml/min. Peak fractions were concentrated using a 4 ml Amicon Ultra 50 kDa concentrator to 22 μM, flash-frozen in liquid nitrogen as 10 μl aliquots and stored at -70°C.

BRCA2^DBDC^Δ Tower and BRCA2^DBDC^ΔC mutants were expressed and purified using the same protocol, except that the anion-exchange chromatography step was omitted.

Phosphorylated BRCA2^DBDC^ was expressed and purified following the protocol described for the unphosphorylated protein, with an added kinase treatment step prior to size-exclusion chromatography. Briefly, following ion exchange chromatography, fractions containing BRCA2^DBDC^ were pooled and supplemented with 2 mM ATP, 5 mM MgCl_2_ and either 0.6 μM CDK2/cyclin A or 0.6 μM CDK2/cyclin E. Reactions were incubated overnight at 4°C, followed by a 30 min incubation at 30°C. The phosphorylated sample was subsequently concentrated and further purified by size exclusion chromatography as described above. To verify complete phosphorylation, purified BRCA2^DBDC^ was resolved on 8% Phos-tag^TM^ gels run at 4°C for 3h at a constant current of 30 mA (Figure S7C).

#### Expression and purification of SS-SUMO-BRCA2^2471–3418^ from human cells

Expi293 suspension cells (0.6 l at 2 × 10^6^ cells/ml) were co-transfected with 300 μg of SS-SUMO-BRCA2^2471–3418^ pcDNA3.1 plasmid and 300 μg of DSS1 pcDNA3.1 plasmid. Plasmids were mixed in 3 ml of Expi293 Expression Medium (Gibco) and combined with 3 ml of Expi293 Expression Medium containing 0.1 mg/ml polyethyleneimine (PEI, Kyfora Bio, Cat: 24765-100). After incubation for 15 min at room temperature, the DNA–PEI mixture was added to the cell culture. Cells were maintained in Expi293 Expression Medium for 72 h at 37°C in a humidified incubator with 5% CO₂ before harvesting.

Cells were harvested by centrifugation at 500 × g for 10 min at 4°C and washed twice with 250 ml PBS. Cell pellets were resuspended in 100 ml of lysis buffer containing 25 mM HEPES pH 7.27, 300 mM NaCl, 10% (v/v) glycerol, 0.2 mM EDTA, 0.1% NP-40, 5 mM MgCl₂, 2 mM ATP, and 0.5 mM TCEP, supplemented with 1 mM PMSF, 1 μM pepstatin A, one EDTA-free protease inhibitor tablet (Roche), 10 μl SuperNuclease (500 U/μl, SinoBiological, Cat: SSNP01), and 250 μl Biotin blocking solution (IBA Lifesciences, Cat: 2-0205-050). Cell suspensions were flash-frozen in liquid nitrogen and stored at -70°C until purification. Frozen cell suspensions were thawed and lysed by sonication using a VCX130 sonicator (Sonics Vibra-Cell) for a total pulse time of 6 min at 60% amplitude (2 s pulse, 5 s pause). Lysates were clarified by centrifugation at 37,565 x g for 30 min at 4°C. The clarified lysate was incubated with 5 ml of Strep-Tactin XT 4Flow High Capacity resin (IBA Lifesciences, Cat: 2-5030-002), pre-equilibrated with OB300 buffer (20 mM HEPES pH 7.27, 300 mM NaCl, 2 mM MgCl₂, 10% glycerol, and 0.2 mM EDTA) for 2 h at 4°C with end-over-end rotation. The flow-through was collected by gravity flow, and the resin was washed three times with 10 ml of OB300 buffer supplemented with 2 mM ATP and 0.5 mM TCEP, followed by three washes with 10 ml of OB150 buffer (20 mM HEPES, pH 7.27, 150 mM NaCl, 2 mM MgCl₂, 10% glycerol, and 0.2 mM EDTA) supplemented with 0.5 mM TCEP. Bound protein was released by on-column cleavage with SUMO protease. Four consecutive 1 ml aliquots of elution buffer (OB150 supplemented with 0.5 mM TCEP and 1 μM SUMO protease) were applied to the column, and the resulting eluates were pooled. The pooled sample was concentrated using a 4 ml Amicon Ultra 50 kDa molecular concentrator (Millipore) and clarified by centrifugation at 15,000 × g for 10 min before being loaded onto a Superdex 200 Increase 10/300 GL column (Cytiva) equilibrated in 25 mM HEPES pH 7.27, 150 mM NaCl, 2.5% (v/v) glycerol, and 0.5 mM TCEP. Size-exclusion chromatography was performed at a flow rate of 0.5 ml/min. Peak fractions were concentrated using a 0.5 ml Amicon Ultra 30 kDa concentrator to a final concentration of 20 μM, flash-frozen in liquid nitrogen as 4 μl aliquots, and stored at -70°C.

#### Expression and purification of RAD51 and RAD51 C319S mutant

Approximately 100 ng of pMBP4-RAD51 plasmid (Brouwer et al., 2018) was transformed into 100 µl of Rosetta DE3 cells using heat shock method. Transformed cells were plated on LB agar supplemented with 100 µg/ml ampicillin and incubated overnight at 37°C. A single colony was used to inoculate 10 ml of 2x TY medium containing 100 µg/ml ampicillin and grown overnight at 37 °C with shaking at 200 rpm. The following day, two 1 l cultures of 2x TY medium supplemented with 100 µg/ml ampicillin were each inoculated with 5 ml of the overnight culture and grown at 37 °C with shaking at 180 rpm until the OD_600_ reached ∼0.7. Protein expression was induced using 0.2 mM IPTG and continued overnight at 18°C with shaking at 180 rpm. Cells were harvested by centrifugation at 4,000 x g for 10 min at 4°C, washed with 300 ml of 1x PBS and resuspended in 50 ml of lysis buffer (25 mM HEPES pH 7.27, 500 mM NaCl, 5 mM imidazole, 1 mM PMSF, 0.5 mM TCEP). Cell suspensions were flash-frozen in liquid nitrogen and stored at -70°C until purification.

Frozen cell pellets were thawed and lysed by sonication using a VCX130 sonicator (Sonics Vibra-Cell) for a total pulse time of 6 min (2 s on, 4 s off) at 80% amplitude. Cell debris was removed by centrifugation at 37,565 x g for 30 min at 4°C. The clarified lysate was filtered through a 0.45 μm syringe filter and loaded onto a 5 ml HisTrap HP column (Cytiva) pre-equilibrated with IMAC buffer A (25 mM HEPES pH 7.27, 500 mM NaCl, 5 mM imidazole and 0.5 mM TCEP) at a flow rate of 1 ml/min. The column was washed with 10 CV of IMAC buffer A and bound proteins were eluted using a linear 0–80% gradient of IMAC buffer B (25 mM HEPES pH 7.27, 500 mM NaCl, 500 mM imidazole, 0.5 mM TCEP) over 25 CV. Fractions containing RAD51 were pooled and diluted with 25 mM HEPES pH 7.27 containing 0.5 mM TCEP to reduce NaCl concentration to 50 mM. The sample was filtered through a 0.22 μm syringe filter before loading onto a 5 ml HiTrap Heparin HP column (Cytiva) pre-equilibrated with Heparin buffer A (25 mM HEPES pH 7.27, 50 mM NaCl, 0.5 mM TCEP) at a flow rate of 3 ml/min. The column was washed with 5 CV of 5% Heparin buffer B (25 mM HEPES, pH 7.27, 1 M NaCl, 0.5 mM TCEP), followed by 10 CV of Heparin buffer A. RAD51 was eluted using a linear gradient of 15–80% Heparin buffer B over 15 CV. RAD51-containing fractions were pooled and concentrated using a 15 ml Amicon Ultra 50 kDa concentrator (Millipore). The concentrated sample was clarified by centrifugation at 15,000 × g for 10 min before being loaded onto a Superdex 200 16/60 GL column (Cytiva) equilibrated in 20 mM HEPES pH 7.27, 300 mM NaCl, 5% glycerol and 1 mM TCEP. Size-exclusion chromatography was performed at a flow rate of 1 ml/min. Peak fractions were pulled (16 μM) and flash-frozen in liquid nitrogen for storage -70°C.

#### Expression and purification of CDK2/cyclin A and CDK2/cyclin E

Plasmids encoding GST-tagged CDK2, HIS-cyclin A2 (171-432aa) and HIS-cyclin E (96-386aa) were obtained from Phil Zegerman laboratory. Each plasmid was separately transformed using heat shock transformation into Rosetta 2 competent cells. Rosetta cells were grown at 37°C until OD_600_ ∼0.6 and protein expression was induced with 1 mM IPTG. Protein expression was continued at 16°C overnight. The *E. coli* cells were harvested by centrifugation at 4,000 xg for 10 min and resulting cell pellet was flash frozen in liquid nitrogen and stored at -70°C.

3 g of cell pellet for each construct was resuspended in 30 ml of lysis buffer (50 mM Tris pH 7.8, 300 mM NaCl, 1 mM TCEP, 1 mM PMSF, 0.1 mg/ml lysozyme) and sonicated separately on ice (2 s pulse, 3 s pause, 50% intensity, 2 min total pulse). To form the CDK2/cyclinA2 and CDK2/cyclin E complexes, corresponding sonicated lysates were then mixed and further sonicated (2 s pulse, 3 s pause, 50% intensity, 1 min total pulse). The mixed lysate was centrifuged at 30,000 x g for 30 min at 4°C and the resulting supernatant was filtered through 0.45 µm syringe filter (CA membrane). The clarified lysate was flowed through 3 ml of nickel resin (Qiagen) pre equilibrated with buffer A (50 mM Tris pH 7.8, 300 mM NaCl, 1 mM TCEP). Unbound protein was washed by flowing 20 ml of buffer A before the protein being eluted with HIS elution buffer (50 mM Tris pH 7.8, 300 mM NaCl, 1 mM TCEP, 500 mM Imidazole). The eluted sample was then applied on 3 ml glutathione affinity resin (Cube Biotech), pre-equilibrated with buffer A and unbound protein was washed with 20 ml of buffer A. The protein was eluted with GST elution buffer (50 mM Tris pH 7.8, 300 mM NaCl, 1 mM TCEP, 30 mM reduced glutathione) and further purified by size exclusion chromatography using HiLoad 16/600 Superdex 200 pg pre-equilibrated with buffer A. Purified CDK2/cyclin complexes were concentrated, flash-frozen in liquid nitrogen and stored in -70°C.

### DNA Oligonucleotides

DNA oligonucleotides were synthesised and HPLC purified by Integrated DNA Technologies (IDT). Lyophilised oligonucleotides were resuspended in Duplex buffer (IDT) to approximate concentration of 100 µM. Oligonucleotide concentrations were determined by measuring absorbance with a NanoDrop spectrophotometer and calculating concentrations using the manufacturer-provided extinction coefficients. To generate double-stranded and tailed DNA substrates, complementary oligonucleotides were mixed at equimolar concentrations in Duplex buffer (IDT) to a final concentration of 20 µM. Samples were annealed by heating to 95°C for 5 min, followed by gradual cooling to room temperature. All oligonucleotides were stored at -20°C. The sequences of all DNA oligonucleotides used in this study are listed in Table S2.

### Electrophoretic Mobility Shift Assay (EMSA)

To assess interaction of RAD51 and BRCA2^DBDC^ with DNA, 10 µl binding reactions were prepared containing 0.5 µM, 1 µM, 1.5 µM and 2 µM BRCA2^DBDC^ (with or without 4 µM RAD51) and 0.25 µM Alexa Fluor 488-labelled DNA in binding buffer (25 mM HEPES pH 7.27, 150 mM NaCl, 5 mM MgCl_2_, 2 mM ATP, 0.5 mM TCEP). Reactions were incubated on ice for 30 min. Prior to electrophoresis, samples were mixed 1:1 (v/v) with 10 µl of loading buffer (binding buffer supplemented with 10% (v/v) glycerol). Samples were resolved on a pre-run 0.5% (w/v) agarose gel in 1 x Tris-boric acid (TB) buffer pH 8.0 at 60 V for 3h at 4°C. Fluorescently labelled DNA was visualised using Typhoon FLA9000 scanner (473 nm excitation). Specific protein concentrations for each experiment are indicated in the corresponding figures, and DNA substrates sequences are reported in Table S2.

### Glycerol Gradient

150 µl reactions containing 2 µM BRCA2^DBDC^, 4 µM RAD51, and 0.25 µM Alexa Fluor 488-labelled tailed DNA substrate (15 bp duplex with a 30 nt 3’ overhang) were assembled in binding buffer (25 mM HEPES pH 7.27, 150 mM NaCl, 2 mM ATP, 5 mM MgCl₂, 0.5 mM TCEP). Control samples containing 0.25 µM DNA with either BRCA2^DBDC^ or RAD51 were prepared under identical conditions and processed in parallel to determine the individual migration profiles of each protein. Samples were layered onto 4 ml 10–30% (v/v) glycerol gradients prepared using a Gradient Master model 108 (Biocomp) and centrifuged at 35,000 rpm for 18 h at 4°C using a SW60Ti rotor (Beckman Coulter). Following centrifugation, gradients were manually fractionated into 200 µl aliquots. Protein migration was analysed by SDS–PAGE on 4–12% Bis-Tris 26-well polyacrylamide gels (Invitrogen), followed by Coomassie Brilliant Blue staining. DNA distribution across the gradient was analysed by resolving fractions on pre-run 0.5% (w/v) agarose gels in 1 × TB pH 8.0 buffer at 60 V for 3 h at 4°C. Alexa Fluor 488-labelled DNA was visualised using a Typhoon FLA9000 scanner (473 nm excitation).

### Negative-stain EM

TEM images were acquired using a Talos F200X G2 microscope (Thermo Fisher Scientific) operated at 200 kV. TEM images were recorded using a Thermo Scientific Ceta CMOS camera. TEM grids (continuous carbon film on 300 mesh Cu, EM Resolutions Ltd.) were glow discharged using a Quorum Technologies GloQube instrument at a current of 25 mA for 60 s. Specimens for investigation were incubated on the grids for 60 s before being negative-stained using 2% (w/v) uranyl acetate solution for 60 s. Micrographs were collected at a nominal magnification of 74,000 x.

To assess assembly of RAD51 filaments on a range of DNA substrates (Figure 1B), 4 µM RAD51 was mixed with 0.25 µM of corresponding DNA and 1 µM BRCA2^DBDC^ in binding buffer (25 mM HEPES pH 7.27, 150 mM NaCl, 2 mM ATP, 5 mM MgCl₂, 0.5 mM TCEP) and immediately diluted 1:1 (v/v) with dilution buffer (25 mM HEPES pH 7.27, 150 mM NaCl, 0.5 mM TCEP), followed by incubation at room temperature for 20–30 min prior to negative-stain grid preparation. Control reactions were prepared as described above but BRCA2^DBDC^ was not included in the samples. Filaments were manually counted from at least 10 micrographs for each condition and their medians and standard deviations were calculated.

To examine the effect of BRCA2^DBDC^ΔC, BRCA2^DBDC^ΔTower and phosphorylated BRCA2^DBDC^ on assembly of RAD51 filaments, reactions were prepared as described above using tailed DNA substrate (15 bp duplex with a 30 nt 3’ overhang, Figure 1B).

To examine the effect of ATP and divalent cations on RAD51 filament assembly, 4 µM RAD51 was incubated in buffer containing 25 mM HEPES pH 7.27, 150 mM NaCl, 0.5 mM TCEP and 0.25 µM tailed DNA substrate (15 bp duplex with a 30 nt 3’ overhang, Figure 1B), supplemented with the indicated components: 2 mM ATP and 5 mM MgCl₂; 2 mM ATP and 5 mM CaCl₂; 5 mM MgCl₂; 5 mM CaCl₂; 2 mM ATP. Following assembly, samples were immediately diluted 1:1 (v/v) with dilution buffer (25 mM HEPES pH 7.27, 150 mM NaCl, 0.5 mM TCEP) and incubated at room temperature for 20–30 min prior to negative-stain grid preparation.

### Cryo-EM

#### Sample preparation for magnesium dataset

4 µM RAD51 was incubated with 0.25 µM DNA (15 bp duplex with a 30 nt 3’ overhang, Figure 1B) and 2 µM BRCA2^DBDC^ (purified from insect cells) in buffer containing 25 mM HEPES pH 7.27, 150 mM NaCl, 2 mM ATP, 5 mM MgCl_2_ and 0.5 mM TCEP. Sample was incubated on ice for ∼30 min before applying on Copper R1.2/1.3 300 grids (Quantifoil) and vitrification.

#### Sample preparation for calcium dataset

4 µM RAD51 was incubated with 0.25 µM DNA (15 bp duplex with a 30 nt 3’ overhang, Figure 1B) and 2 µM BRCA2^DBDC^ (purified from human cells) in buffer containing 25 mM HEPES pH 7.27, 150 mM NaCl, 2 mM ATP, 5 mM CaCl_2_ and 0.5 mM TCEP. Sample was incubated on ice for ∼30 min and diluted 4x (v/v) with dilution buffer (25 mM HEPES pH 7.27, 150 mM NaCl, 0.5 mM TCEP) before incubating on graphene oxide UltrAuFoil R1.2/1.3 300 grids (Quantifoil) and vitrification.

#### Vitrification protocol

To make graphene oxide grids, UltrAuFoil R1.2/1.3 300 grids (Quantifoil) were glow discharged for 5 min using a PELCO easiGlow system (0.38 mBar, 25 mA, negative polarity) followed by 60 s incubation with 3 µl of freshly prepared 0.2 mg/ml graphene oxide solution (GOgraphene). Graphene oxide was then blotted away using blotting paper and washed three times by incubating with 20 µl water drops. Grids were then air dried for at least an hour before vitrification.

Copper R1.2/1.3 300 grids (Quantifoil) were glow discharged for 1 min using a PELCO easiGlow system (0.38 mBar, 25 mA, negative polarity). 3 µl of sample was applied on a grid before plunge-freezing in liquid ethane using a Vitrobot Mark IV robot (Thermo Fisher Scientific), set to 100% humidity, 4°C, 4 s blot time and blot force 0.

#### Grid screening and data collection

All data were recorded at the Cryo-EM facility of the University of Cambridge in the Department of Biochemistry. Grids were screened with a 200 keV Talos Arctica microscope fitted with a Falcon 3EC detector (Thermo Fisher Scientific) at 37,000 magnification and with an applied defocus of -4 µm. The Titan Krios data collection parameters are reported in Table S1.

#### Data processing

All image processing was performed within the cryoSPARC platform (v4.4.1; (Punjani et al., 2017)). Raw movies were imported and subjected to full-frame and patch-based motion correction using Patch Motion Correction. Contrast transfer function (CTF) parameters were estimated per micrograph using Patch CTF Estimation. For Dataset 3, micrograph quality was additionally screened using the cryoSPARC Micrograph Junk Detector to remove contaminated or otherwise unsuitable exposures prior to particle picking.

#### Dataset 1 and 2 (magnesium conditions)

For Dataset 1, particles were picked using Topaz (see below, (Bepler et al., 2019)), yielding 35,831 candidate particles from 1,088 exposures. After extraction, 31,754 particles were subjected to iterative 2D classification, from which 8,840 well-defined particles were retained.

For Dataset 2, an initial Topaz training set was generated using 2D class averages derived from the calcium dataset (40 exposures; 245 particles). This yielded an initial round of Topaz picking followed by 2D classification and selection of 4,655 particles from 461,078 extracted candidates. A second, expanded Topaz training set (96 exposures; 593 particles) was then used to re-pick the full Dataset 2, producing 129,119 candidates, of which 116,423 were extracted. Subsequent 2D classification yielded 13,807 high-quality particles.

Particles from Datasets 1 and 2 were combined and subjected to Non-uniform (NU) refinement using an ab-initio model that was generated using particles from the calcium dataset (see below, Figure S5B), low-pass filtered to 30 Å, to avoid model bias. NU refinements yielding an initial reconstruction at 3.0 Å resolution (22,647 particles). This was followed by reference motion correction, further NU refinement (20,632 particles; 2.9 Å) and heterogeneous 3D classification into six classes (28,083; 17,031; 12,366; 16,280; 13,663; and 6,923 particles, respectively). The best-resolving classes were further refined by NU refinement to 3.3 Å (28,076 particles). In parallel, previously mentioned NU refinement (20,632 particles; 2.9 Å) was followed by 3D classification as result of which 13,663 particles were selected and combined with output particles of NU Refinement to 3.3 Å (28,076 particles). Duplicate particles were removed, yielding a consolidated set of 35,016 unique particles. Next, multiple iterations of heterogenous refinement, local and global CTF refinement and NU refinement were performed. Final NU refinement yielded 3.2 Å reconstruction (18,805 particles). Detailed workflow of data processing for magnesium dataset is included in Figure S5A.

#### Dataset 3 (calcium conditions)

For Dataset 3, initial particle picking was performed using Topaz (Bepler et al., 2019), yielding 1,260,784 candidate particles from 10,119 exposures. After extraction, 1,088,843 particles were subjected to iterative 2D classification, from which 13,010 well-defined particles were retained and used for Template Picker (10,119 exposures; 3,924,970 candidates). After extraction (3,208,096 particles), iterative 2D classification was performed, and two sets of particles were selected (206,156 and 355,159 particles). The set of 206,156 high-quality particles was used to generate two ab-initio models. The most prominent class (160,408 particles, also used as ab-intio model for magnesium datasets, see above and Figure S5) was used as initial model in combination with selected 355,159 particles for NU refinement (355,159 particles; 2.2 Å). Per-particle defocus and beam-tilt parameters were optimized through iterative Global CTF Refinement and Local CTF Refinement, improving the map to 2.1 Å (355,159 particles). A subset of the best particles was then selected (187,410 particles; 2.1 Å), followed by Reference-based Motion Correction to correct for residual per-particle motion. Subsequent NU refinement yielded a reconstruction at 2.0 Å resolution (185,921 particles). Final 3D classification separated the dataset into two conformational/occupancy states (101,097 and 84,812 particles), and the predominant class was refined to a final resolution of 2.1 Å (100,963 particles). Detailed workflow of data processing for calcium dataset is included in Figure S5B.

### Model building and refinement

An atomic model comprising 8 RAD51-ATP protomers, 15 bp of dsDNA and a 7-nt 3’-ssDNA overhang, 8 ATP and 15 Ca^2+^ ions was built into the 3D map at 2.2 Å obtained for the calcium dataset in Coot (Emsley et al., 2010). The model was improved by cycles of real-space refinement in Phenix (Liebschner et al., 2019) interspersed with model rebuilding in Coot. The sharpened map in cryoSPARC (Punjani et al., 2017) was used in refinement alongside the unsharpened map. 1251 waters that were visible in the sharpened map were refined and included in the final model.

The high-resolution filament structure obtained under Ca2+ buffer conditions was used as the starting model to fit the 3.2 Å 3D map derived from the combined Mg2+ datasets. An atomic model comprising 7 RAD51 protomers, 15 bp of DNA and a 3-nt 3’-ssDNA overhang, 7 ATP and 7 Mg2+ ions was built into the map, and map fitting was improved by one round of real-space refinement in Phenix.

Statistics for cryo-EM data collection, processing and real-space refinement can be found in Table S1.

### AlphaFold3 structure prediction

The BRCA2^DBDC^– RAD51 – DNA complex was modelled using the AlphaFold3 web server (Abramson et al., 2024). Amino acid sequences corresponding to BRCA2 residues 2471–3418, DSS1 and six copies of RAD51 were obtained from UniProt (The UniProt Consortium et al., 2025) and submitted as input sequences for complex structure prediction. The prediction included six ATP molecules and twelve Mg²⁺ ions. The DNA consisted of a 15-bp double-stranded DNA duplex with a 30 nt 3′ single-stranded overhang (Figure 1B).

### Mass photometry

Mass photometry measurements were performed using a Refeyn OneMP mass photometer (Refeyn Ltd.). Proteins were diluted immediately before measurement in 25 mM HEPES pH 7.27, 150 mM NaCl, 0.5 mM TCEP to a final concentration of 20 nM. Samples were applied to freshly cleaned microscope coverslips and movies were acquired for 60 s at room temperature. Data were analysed using DiscoverMP (Refeyn) and molecular masses were determined using calibration with protein mass standards (BSA, IgG, Thyroglobulin).

### Chemical crosslinking (XL)

To identify crosslinks between RAD51 and BRCA2^DBDC^, 2 µM BRCA2^DBDC^ was mixed with 4 µM RAD51 (with or without 0.25 µM tailed DNA substrate containing 15 bp of duplex DNA and 30 nt of 3’ overhang, Figure 1B) in binding buffer (25 mM HEPES pH 7.27, 150 mM NaCl, 5 mM MgCl_2_, 2 mM ATP, 0.5 mM TCEP). Immediately after, reactions were supplemented with either 2 mM Ethyl-3-[3-dimethylaminopropyl]carbodiimide hydrochloride (EDC, Thermo Fisher Scientific) and 5 mM N-hydroxysulfosuccinimide (Sulfo-NHS, Thermo Fisher Scientific) or 1 mM BS^3^. Crosslinking reactions with EDC/Sulfo-NHS and BS^3^ were incubated for 1 h at room temperature and 4°C, respectively. Next, samples were mixed with SDS loading dye, boiled for 3 min at 95°C and resolved on 4-12% gradient Bis-Tris polyacrylamide gel (Merck). Gel bands corresponding to crosslinked species were cut out and frozen at -20°C until mass spectrometry analysis.

### Mass spectrometry

#### Sample preparation

Gel bands were rinsed 2-3 times in Milli-Q water. They were then cut into small pieces (∼1x1 mm) with a clean scalpel and transferred to protein Lobind 1.5 ml Eppendorf tube. All steps were carried out at room temperature and shaking (800 rpm), unless otherwise stated. Gel pieces were destained in 0.1 M ammonium bicarbonate (ABC)/acetonitrile (ACN) (1:1, vol/vol) for 15 min. Next, 100% ACN was added to dehydrate the gel pieces. Samples were reduced in 0.1 M ABC/10 mM TCEP (tris(2-carboxyethyl)phosphine) for 30 min. The gel was dehydrated again in 100% ACN. Samples were subsequently alkylated in 0.1 M ABC/50 mM chloroacetamide for 30 min in the dark. This was followed by dehydration using 100% ACN. Samples were digested in a trypsin solution (10 ng/µl trypsin (Promega) in 10 mM ABC, 10% ACN (vol/vol)) at 37°C for 16–20 h. Post digestion, peptides (supernatant) were collected separately in a new LoBind Eppendorf tube. Peptides were further extracted from the gel (2x times) with 5% formic acid/ACN (1:2 vol/vol) at 37°C for 15 min. All supernatants were combined and evaporated in a vacuum centrifuge before LC-MS injection.

#### LC-MS/MS and data analysis for protein identification

Sample preparation of the gel band corresponding to DSS1 (Figure S1A, Data S1) was done as described above but trypsin digestion was followed by additional digestion with Chymotrypsin (1:40, Promega) at 25°C for 18–20 h.

Peptides were separated by nano liquid chromatography (Thermo Scientific Ultimate 3000) coupled to a Q Exactive mass spectrometer equipped with an Easy-Spray source (Thermo Fisher Scientific). Peptides were trapped onto a C18 PepMap100 precolumn (300 µm i.d.x5 mm, 100 Å, Thermo Fisher Scientific) using Solvent A (0.1% formic acid in HPLC grade water). The peptides were further separated onto an Easy-Spray C18 column (75 µm i.d., 50 cm length, Thermo Fisher Scientific) using a 15 min (15–38% solvent B (0.1% formic acid in acetonitrile)) linear gradient at a flow rate 200 nl/min. The raw data were acquired on the mass spectrometer in a data-dependent acquisition mode (DDA). Full-scan MS spectra were acquired in the Orbitrap (Scan range 350-1500 m/z, resolution 70,000; AGC target, 3e^6^; maximum injection time, 50 ms). The 5 most intense peaks were selected for higher-energy collision dissociation (HCD) fragmentation at 30% of normalized collision energy. HCD spectra were acquired in the Orbitrap at resolution 17,500; AGC target 5e^4^; maximum injection time 120 ms with fixed mass at 180 m/z. Charge exclusion was selected for unassigned and 1+ ions. The dynamic exclusion was set to 5 s. Tandem mass spectra were searched using Sequest HT in Proteome Discoverer software version 1.4 against a *Homo sapiens* protein sequence database containing 20,418 protein entries (Proteome ID: UP000005640) and 292 common contaminants. During database search, carbamidomethylation was set as the fixed modification and oxidation on methionine, N-terminal acetylation, deamidation on asparagine and glutamine were set as variable modifications. Two missed cleavages were permitted. Peptide mass tolerance was set at 20 ppm on the precursor and 0.6 Da on the fragment ions. Data was filtered at FDR below 1% at the peptide level. All other parameters were maintained as default.

#### LC-MS/MS analysis for crosslinked samples

##### Samples crosslinked with EDC/Sulfo-NHS

Peptides were separated by nano liquid chromatography (Thermo Scientific Ultimate 3000 RSLC) coupled to a Q Exactive mass spectrometer equipped with an Easy-Spray source (Thermo Fisher Scientific). Peptides were trapped onto a C18 PepMap100 precolumn (300 µm i.d.x5 mm, 100 Å, Thermo Fisher Scientific) using Solvent A (0.1% formic acid, HPLC grade water). The peptides were further separated onto an Aurora® Frontier™ XT C18 UHPLC column (60 cm x 75 μm, ionopticks) using a 120 min linear gradient (12% to 40% solvent B (0.1% formic acid in acetonitrile)) at a flow rate 200 nl/min. The raw data were acquired on the mass spectrometer in a data-dependent acquisition mode (DDA). Full-scan MS spectra were acquired in the Orbitrap (scan range 350–1500 m/z, resolution 70,000; AGC target, 3e^6^, maximum injection time, 50 ms). The 20 most intense peaks were selected for higher-energy collision dissociation (HCD) fragmentation at 30% of normalized collision energy. HCD spectra were acquired in the Orbitrap at resolution 17,500, AGC target 5e^4^, maximum injection time 120 ms with fixed mass at 180 m/z. Charge exclusion was selected for unassigned and 1+ ions. The dynamic exclusion was set to 40 s.

##### Samples crosslinked with BS^3^

Peptides were separated by nano liquid chromatography (Thermo Scientific Ultimate 3000) coupled to a Q Exactive mass spectrometer equipped with an Easy-Spray source (Thermo Fisher Scientific). Peptides were trapped onto a C18 PepMap100 precolumn (300 µm i.d.x5 mm, 100 Å, Thermo Fisher Scientific) using Solvent A (0.1% formic acid in HPLC grade water). The peptides were further separated onto an Easy-Spray C18 column (75 µm i.d., 50 cm length, Thermo Fisher Scientific) using a 30 min (15–38% solvent B) or 60 min (15–35% solvent B (0.1% formic acid in acetonitrile)) linear gradient at a flow rate 200 nl/min. The raw data were acquired on the mass spectrometer in a data-dependent acquisition mode (DDA). Full-scan MS spectra were acquired in the Orbitrap (Scan range 350-1500 m/z, resolution 70,000; AGC target, 3e^6^, maximum injection time, 50 ms). The 10 most intense peaks were selected for higher-energy collision dissociation (HCD) fragmentation at 30% of normalized collision energy. HCD spectra were acquired in the Orbitrap at resolution 17,500, AGC target 5e^4^, maximum injection time 120 ms with fixed mass at 180 m/z. Charge exclusion was selected for unassigned and 1+ ions. The dynamic exclusion was set to 5 s (for 30 min gradient) or 20 s (for 60 min gradient).

#### Data analysis

Crosslinked peptide identification was performed using pLINK3 (Chen et al., 2019). Database search was performed against a target-decoy database of combination of *Homo sapiens* (UP000005640) or *Spodoptera frugiperda* (UP000829999) and *Escherichia coli* BL21-DE3 (UP000002032), containing 24,868 or 31,197 total protein entries respectively, including 292 common laboratory contaminants as well as three user-defined tagged protein sequences of BRCA2^DBDC^-6HIS, RAD51 and DSS1. Endoprotease trypsin was set as the endoprotease, with a maximum missed cleavage of three. Carbamidomethylation (C) was set as a fixed modification. Oxidation (M) and acetylation (N-terminus) were set as variable modifications. A false discovery rate of 5% was applied at the peptide-pair level. Precursor and fragment mass tolerances of 10 ppm and 20 ppm were maintained respectively. EDC (crosslinked mass of 18.011 Da on D/E residues) or BS^3^ (crosslinked mass of 138.068 on K) were defined as the crosslinkers. All other parameters were maintained as default. Crosslinked peptides were manually validated in pLabel (Li et al., 2005; Wang et al., 2007).

#### Sample preparation for phosphorylated samples

Purified proteins were diluted in buffer containing 4 M urea, 0.1 M ammonium bicarbonate, incubated for 10 min at room temperature, at 750 rpm and subsequently reduced with 10 mM tris(2-carboxyethyl)phosphine) and alkylated (in the dark) with 50 mM 2-chloroacetamide, for 30 min each, at room temperature, at 750 rpm. Next, a pre-digestion with Lys C (Wako, 1:100) was performed for 2 h at 3°C. This was proceeded with 16–18 h digestion with trypsin (Promega, 1:40), supplemented with 2 mM calcium chloride at 37°C and 750 rpm. The digest was acidified to reach 5% final concentration of formic acid. Digested peptides were loaded onto C18 stage tips (Rappsilber et al., 2003), pre-activated and equilibrated with 100% acetonitrile (ACN) and 0.1% trifluoroacetic acid (TFA), respectively. Samples were loaded onto the stage-tips and subsequently washed with 0.1 % TFA and eluted in 50% ACN/0.1% TFA. Eluted peptides were dried in a speed-vac. Phosphorylated peptides were enriched using Titanium Dioxide TopTips (Glygen, TT1TIO.96), as described in (Holder et al., 2020). Briefly, the columns were washed with 50 µl of elution buffer (5% ammonium hydroxide). Next the columns were equilibrated thrice with 65 µl of loading buffer (80% ACN, 5% TFA, 1 M glycolic acid). Peptides were resuspended in the loading buffer and loaded onto the columns. This was followed by step-wise washes with twice in 65 µl loading buffer, once in 65 µl Wash buffer 1 (80% ACN, 0.2% TFA) and lastly twice with 65 µl Wash buffer 2 (20% ACN). Enriched phosphopeptides were eluted from the column with 20 µl elution buffer (twice). Peptides were eluted directly in a tube containing 20 µl 20% formic acid and evaporated to dryness before LC-MS/MS injection.

#### LC-MS/MS and data analysis for phosphoenriched samples

Peptides were separated by nano liquid chromatography (Thermo Scientific Ultimate 3000) coupled to a Q Exactive mass spectrometer equipped with an Easy-Spray source (Thermo Fisher Scientific). Peptides were trapped onto a C18 PepMap100 precolumn (300 µm i.d.x5 mm, 100 Å, Thermo Fisher Scientific) using Solvent A (0.1% formic acid, HPLC grade water). The peptides were further separated onto an Easy-Spray C18 column (75 µm i.d., 50 cm length, Thermo Fisher Scientific) using a 60 min linear gradient (15% to 35% solvent B (0.1% formic acid in acetonitrile) at a flow rate 200 nl/min. The raw data were acquired on the mass spectrometer in a data-dependent acquisition mode (DDA). Full-scan MS spectra were acquired in the Orbitrap (Scan range 350-1500 m/z, resolution 70,000; AGC target, 3e^6^; maximum injection time, 50 ms). The 10 most intense peaks were selected for higher-energy collision dissociation (HCD) fragmentation at 30% of normalized collision energy. HCD spectra were acquired in the Orbitrap at resolution 17,500; AGC target 5e^4^; maximum injection time 120 ms with fixed mass at 180 m/z. Charge exclusion was selected for unassigned and 1+ ions. The dynamic exclusion was set to 20 s.

Tandem mass spectra were searched using Sequest HT in Proteome Discoverer v1.4.0.288 (Thermo Fisher Scientific) against a Homo sapiens protein sequence database containing 20,418 protein entries (Proteome ID: UP000005640) or Spodoptera frugiperda protein sequence database containing 26,746 protein entries (Proteome ID: UP000829999) and 292 common contaminants along with the corresponding tagged protein sequences. During database search, carbamidomethylation was set as the fixed modification and oxidation on methionine, N-terminal acetylation, deamidation on asparagine and glutamine and phosphorylation on serine, threonine and tyrosine were set as variable modifications. Two missed cleavages were permitted. Peptide mass tolerance was set at 20 ppm on the precursor and 0.6 Da on the fragment ions. Data was filtered at FDR below 1% at the peptide level. All other parameters were maintained as default.

#### LC-MS/MS and data analysis for phosphorylated samples (without phosphoenrichment)

Peptide samples were analysed using an UltiMate 3000 RSLCnano liquid chromatography system coupled to a Thermo Scientific Q Exactive classic mass spectrometer. Peptides were separated using an IonOpticks Aurora Frontier column (60 cm × 75 µm internal diameter) over a 60-min liquid chromatography gradient. The column temperature was maintained at 40°C, with a flow rate of 200 nl/min. Mass spectrometric data were acquired in positive-ion mode using data-dependent acquisition (DDA). Full MS scans were acquired over an m/z range of 350–1500 at a resolution of 70,000 with an automatic gain control (AGC) target of 3e^6^ and a maximum injection time of 50 ms. The ten most intense precursor ions were selected for fragmentation by higher-energy collisional dissociation (HCD), using a normalised collision energy of 30. MS/MS spectra were acquired at a resolution of 17,500 with an AGC target of 5e^4^, a maximum injection time of 120 ms, and a precursor isolation window of 1.5 m/z. Dynamic exclusion was set to 20 s to minimise repeated fragmentation of the same precursor ions.

Raw mass spectrometry data were processed using Proteome Discoverer v1.4.0.288 (Thermo Fisher Scientific). Peptide-spectrum matches were identified using the SEQUEST HT search engine against a Spodoptera frugiperda protein database (Uniprot release from 2026-02-02) supplemented with contaminant sequences and the relevant recombinant protein sequences. Trypsin was specified as the proteolytic enzyme, allowing up to two missed cleavages. Precursor and fragment mass tolerances were set to 20 ppm and 0.6 Da, respectively. Carbamidomethylation of cysteine was set as a fixed modification, while protein N-terminal acetylation, methionine oxidation, lysine carbamylation, asparagine/glutamine deamidation, and serine/threonine/tyrosine phosphorylation were specified as variable modifications. Peptide-spectrum matches were validated using Percolator, with a target false discovery rate (FDR) of 1% (strict) and 5% (relaxed), based on q-values and final results were filtered at a strict FDR of 1%. Phosphorylation site localisation was assessed using phosphoRS 3.0. Protein grouping was performed using the strict maximum parsimony principle, treating leucine and isoleucine as equivalent residues. Peptide and protein areas were determined using the precursor ion area detector in Proteome Discoverer. Tandem mass spectra (MS/MS) were manually inspected to verify phosphorylation site localisation.

### LC-MS

The protein LC-MS analysis was conducted on the mass spectrometer Xevo G2-S coupled with UPLC system. The column used for the LC was Acquity UPLC Protein BEH C4 with dimensions 2.1 mm X 50 mm. The gradient for the method was: time 0 min, flow rate 0.2 ml/min for composition 95% A solution (water with 0.1% formic acid) and 5% B (100% acetonitrile), Time 1.00, 95% A and 5% B, Time 5 min, 0% A and 100% B, Time 6 min 0 % A and 100% B and Time 7 min 95% A and 5% B. The data were processed by MassLynx software that controls LC-MS analysis and runs Xevo.

### Native mass spectrometry analysis

The BRCA2^DBDC^ and RAD51 proteins were buffer exchanged into 200 mM ammonium acetate pH 7.0 using Amicon 10 kD molecular weight cut-off (MWCO) filters (Merck). The BRCA2^DBDC^ and RAD51 concentration were adjusted to 2 and 1 μM for the individual native MS analysis, respectively. For the complex reactions (BRCA2^DBDC^-RAD51, BRCA2^DBDC^-DNA, RAD51-DNA, and BRCA2^DBDC^-RAD51-DNA samples), the BRCA2^DBDC^, RAD51 and DNA were mixed at final concentrations of 0.2 μM, 0.4 μM and 25 nM, respectively. All samples were prepared in 200 mM ammonium acetate containing ATP and magnesium acetate at final concentrations of 2 and 5 μM, respectively.

For native MS analysis, 3 μl of each sample was loaded into an in-house-prepared gold-coated borosilicate capillary and introduced by nano-electrospray ionization into a Q Exactive UHMR hybrid quadrupole-Orbitrap mass spectrometer (Thermo Fisher Scientific). The instrument settings were operated in positive-ion mode with a capillary voltage of 1.0 kV, capillary temperature of 200°C, in-source trapping voltage of 60 V, AGC target of 2e^5^, and resolution of 12,500. Raw MS data were processed using Xcalibur 4.1.5 (Thermo Fisher Scientific), and UniDec software v5.1.1(Marty et al., 2015).

### RAD51 pull-down assay

Dynabeads His-Tag Isolation and Pulldown magnetic beads (Invitrogen, Cat: 10103D) were equilibrated by washing three times with 1 ml of 25 mM HEPES pH 7.27, 150 mM NaCl. To reduce non-specific binding, the beads were passivated by incubating with 0.5 ml of passivation buffer (25 mM HEPES pH 7.27, 150 mM NaCl, 0.5% v/v Tween-20, 1 mg/ml BSA) for 30 min at 10°C with agitation at 1000 rpm. Following passivation, beads were washed three times with 0.5 ml of pull-down buffer (25 mM HEPES pH 7.27, 150 mM NaCl, 20 mM imidazole, 2.5% v/v glycerol, 0.01% v/v NP-40, 0.5 mM TCEP).

Solutions of BRCA2^DBDC^, BRCA2^DBDC^ΔTower, BRCA2^DBDC^ΔC were prepared at a concentration of 1 µM, while RAD51 was prepared at concentration of 4 µM, in pull-down buffer. 50 µl of 1 µM BRCA2 fragments were mixed with 10 µl of Dynabeads and incubated for 1 h at 10°C with shaking (1000 rpm). Beads were captured on magnetic rack and washed once with 0.5 ml of pull-down buffer. Subsequently, 50 µl of 4 µM RAD51 solution was added to each condition (including the control beads that were not incubated with BRCA2^DBDC^) and incubated for 1 h at 10°C with shaking (1000 rpm). Beads were captured on a magnetic rack and washed once with 0.5 ml of pull-down buffer. Bound proteins were eluted in two sequential rounds by incubating the beads with 50 µl of elution buffer (25 mM HEPES pH 7.27, 150 mM NaCl, 500 mM imidazole, 2.5% v/v glycerol, 0.01% v/v NP-40, 0.5 mM TCEP) for 15 min at 10°C (1000 rpm). After collecting the second elution, beads were mixed with 50 µl of 1x SDS loading dye and incubated for 10 min at 95°C. Samples were resolved on 4-12% gradient Bis-Tris polyacrylamide gel (Invitrogen) using 1x MES buffer.

### Fluorescent labelling of RAD51 C319S

Purified RAD51 C319S was fluorescently labelled with Alexa Fluor 488 C2 maleimide (Invitrogen, A102254) according to manufacturer’s instructions. Briefly, 500 µl of 51 µM RAD51 C319S in 20 mM HEPES pH 7.27, 300 mM NaCl, 5% glycerol, 1 mM TCEP was mixed with 62 µl of 10 mM Alexa Fluor 488 dissolved in DMSO. The reaction was incubated for 18h at 4°C protected from light. Labelling was terminated by addition of 30 mM β-mercaptoethanol followed by further 30 min incubation at 4°C. The labelled protein was purified from free Alexa Fluor 488 on a Superdex 200 Increase 10/300 GL column (Cytiva) equilibrated in 25 mM HEPES pH 7.27, 300 mM NaCl and 5% glycerol and 0.5 mM TCEP. Size-exclusion chromatography was performed at a flow rate of 0.5 ml/min. The protein concentration was estimated by Coomassie Brilliant Blue staining and dye concentration was measured spectrophotometrically. Degree of protein labelling was estimated to be 0.45. The labelled protein was flash-frozen in liquid nitrogen as 10 μl aliquots and stored at - 70°C.

### Single-molecule imaging using optical trapping system

Single-molecule experiments were performed using a commercially available C-Trap instrument (LUMICKS). Protein channels of the microfluidic flow cell were passivated with BSA (20 mg/ml in PBS) with at least 500 µl flown through each channel before use. Biotinylated hybrid DNA substrates (LUMICKS, SKU: 00027.2) were tethered between 4.34 µm streptavidin-coated polystyrene beads at a trap stiffness of 0.23 pN/nm using a laminar flow cell and a bead concentration of 0.005% (w/v). The presence of the ssDNA gap was confirmed by comparison with the built-in worm-like chain model in the acquisition software.

For the imaging of BRCA2^DBDC^-dependent RAD51 loading, DNA tethers were stretched to 15 pN force. 0.005% (w/v) streptavidin beads and DNA (0.06 ng/µl) were kept in PBS in their respective multifluidic channels throughout the experiment. To generate the ssDNA gap, the tethered dsDNA construct was transferred to a channel containing 25 mM HEPES pH 7.27 and 10 mM NaCl. Here, the lower salt concentration facilitates DNA melting and the removal of the 5,005 nt DNA strand between the two nicks, upon overstretching, producing the desired gap. Gapped DNA molecules were subsequently moved into a protein channel containing either 25 nM AF488-RAD51 or 25 nM AF488-RAD51 supplemented with 5 nM BRCA2^DBDC^ in reaction buffer consisting of 25 mM HEPES pH 7.27, 150 mM NaCl, 5 mM MgCl₂, 2 mM ATP, 0.01% (v/v) NP-40 and 0.5 mM TCEP.

For confocal imaging, two excitation wavelengths were used: 488 nm for Alexa Fluor 488 and 638 nm for ATTO647-labelled DNA. Fluorescence emission was detected in two channels using a 512/25 nm bandpass filter for the blue channel and a 698/105 nm bandpass filter for the red channel. Fluorescence kymographs were acquired using 3% blue laser power, 3% red laser power, a dwell time of 0.1 ms per pixel, a pixel size of 100 nm, and a line time of 250 ms. Data were analysed with Lakeview software (LUMICKS).

Figure 7D: AF488-RAD51 (blue) and ATTO 647N (red) photon counts were extracted from time bin 1 of each kymograph using Bluelake software (LUMICKS) and plotted as a function of position between the beads (7.5–13.0 µm). Kymographs captured in the opposite orientation were mirrored so that the ssDNA gap faced the same side in all traces, using the ATTO 647N signal as a reference, and traces were shifted where required to align the signal. Photon counts along the DNA at 0.1 µm intervals were background-subtracted using the mean background measured over 2 µm outside the tether. The mean background-subtracted photon counts of AF488-RAD51 (blue) and ATTO 647N (red) are plotted per 0.1 µm position along the DNA tether. The shaded area highlights the ssDNA region, the length of which (2.3 µm) was estimated in Bluelake (LUMICKS) using the freely jointed chain (FJC) model for 5,005-nt ssDNA held at a force of 15 pN. Error bars represent the standard error of the mean (SEM) across n = 6 independent tethers. Kymographs were recorded in reactions containing 25 nM AF488-RAD51 and 5 nM BRCA2^DBDC^.

Figure 7E: AF488-RAD51 (blue) photon counts were extracted from time bin 1 of each kymograph using Bluelake software (LUMICKS). Photon counts at 0.1 µm intervals along the DNA were background-subtracted using the mean background measured along 2 µm outside the tether; the background-subtracted counts were then summed over the analysed 7.0–13.0 µm window to yield a single value per tether, and the mean per condition is shown as a bar chart. Error bars represent the standard error of the mean (SEM; −BRCA2^DBDC^, n = 6; WT, n = 9; ΔC, n = 10; ΔTower, n = 9 independent tethers). P values were calculated using two-sided Mann-Whitney U tests comparing each condition with the -BRCA2^DBDC^ control.

### In vitro phosphorylation assay

In vitro phosphorylation reactions were performed in reaction buffer consisting of 25 mM HEPES pH 7.27, 150 mM NaCl, 2 mM ATP, 5 mM MgCl_2_ and 0.5 mM TCEP. To evaluate phosphorylation efficiency, 2 µM BRCA2^DBDC^ was incubated with varying molar ratios (1:50, 1:100, 1:200 or 1:400) of recombinant CDK2/cyclin A or CDK2/cyclin E complexes. As negative controls, 2 µM BRCA2^DBDC^ was incubated in absence of kinases (control) or 32 U of λ-protein phosphatase (λ-PPase). Reactions were incubated at 30°C for 30 min. To analyse total protein and phosphorylation-dependent mobility shifts, reaction mixtures were resolved on standard 10% SDS-PAGE gels and 8% Phos-tag^TM^ gels (run at 4°C for 3h at a constant current of 30 mA), respectively. Gels were stained with Coomassie Brilliant Blue G-250. For liquid chromatography-tandem mass spectrometry (LC-MS/MS) analysis, 20 µl aliquots of each reaction were immediately flash frozen in liquid nitrogen and stored at -70°C until further processing.

### Multiple sequence alignment

BRCA2 protein sequences from selected vertebrate species: Human (Homo sapiens), Cat (Felis catus), Rat (Rattus norvegicus), Mouse (Mus musculus), Cow (Bos taurus), Whale (Balaenoptera musculus), Chicken (Gallus gallus), Frog (Xenopus tropicalis) and Fish (Danio rerio) were retrieved from the UniProt database (The UniProt Consortium et al., 2025). Multiple sequence alignment was performed using MAFFT (Katoh and Standley, 2013) and visualised with the ClustalX coloring scheme in Jalview (Waterhouse et al., 2009).

## Acknowledgements

Work in this manuscript was supported by the Cryo-EM, Biophysics and Sequencing Facilities in the Department of Biochemistry, University of Cambridge. We thank Kathrine Brookes for preparing common laboratory reagents that supported this work. We thank Dijana Matak Vincovic (Facility for Mass Spectrometry, Yusuf Hamied Department of Chemistry, University of Cambridge) for performing LC-MS analysis. We thank Heather Greer for assistance with electron microscopy at the TEM Facility in the Department of Chemistry, University of Cambridge. We are grateful to Marjorie Fournier and Vaishnavi Ravikumar for performing the mass spectrometry experiments at the Proteomics Facility, Department of Biochemistry, University of Oxford. We are grateful to Kelly Nguyen for providing plasmids and transfection protocols for recombinant protein expression in human cells. Plasmids encoding GST-tagged CDK2, HIS-cyclin A2 (171-432aa) and HIS-cyclin E (96-386aa) were kindly gifted by the Phil Zegerman laboratory.

This work was supported by a Wellcome Discovery Award (221892/Z/20/Z) to L.P.. Research in the C.V.R. laboratory is supported by the European Research Council (ERC) Advanced Grant (EP/Y029259/1). The TEM Facility was funded by EPSRC Underpinning Multi-User Equipment Call (EP/P030467/1). Facility for Mass Spectrometry (Yusuf Hamied Department of Chemistry, University of Cambridge) benefited from EPSRC funding.

## Author contributions

P.L. purified recombinant proteins and performed most biochemical and biophysical experiments. P.L., D.S.K. and L.P. solved and analysed cryo-EM structures. P.L., V.M. and L.J. performed C-trap experiments. X. S. and C.R. designed and performed native mass spectrometry experiments. P.L. and L.P. designed the project and wrote the manuscript with input from all authors.

## Data availability

Cryo-EM density maps have been deposited in the Electron Microscopy Data Bank under accession codes EMD-101219 (magnesium), EMD-101218 (calcium), and corresponding atomic models have been deposited in the Protein Data Bank under accession codes PDB: 52AL (magnesium) and PDB: 52AJ (calcium).

The mass spectrometry proteomics data have been deposited in the ProteomeXchange Consortium via the PRIDE (Perez-Riverol et al., 2025) partner repository with the data identifier PXD084175 (XL-MS), PXD085274 (in vitro phosphorylation, phosphoenriched) and PXD085303 (in vitro phosphorylation, without phosphoenrichment). The raw native MS data that were generated in this study have been deposited in the Figshare database https://doi.org/10.6084/m9.figshare.33974560.

All other data generated or analysed during this study are included in the manuscript and Supplementary Information or are available from the corresponding authors upon reasonable request.

