## Supplementary material for "The BRCA2 Tower domain is a nucleation scaffold for RAD51 filament assembly on dsDNA": Table S1

### Cryo-EM data collection and real-space refinement

| | RAD51 - ds-ssDNA - $BRCA2^{DBDC}$ ($Mg^{2+}$) Dataset 1 | RAD51 - ds-ssDNA - $BRCA2^{DBDC}$ ($Mg^{2+}$) Dataset 2 | RAD51 - ds-ssDNA - $BRCA2^{DBDC}$ ($Ca^{2+}$) |
| --- | --- | --- | --- |
| **Data Collection** | | | |
| Microscope | Titan Krios G3 | Titan Krios G3 | Titan Krios G3 |
| Voltage (keV) | 300 | 300 | 300 |
| Detector | Falcon 4i | Falcon 4i | Falcon 4i |
| Collection mode | Counting | Counting | Counting |
| Magnification | 165,000x | 165,000x | 165,000x |
| Defocus range (µm) | -0.6 to -1.8 (0.2) | -0.6 to -1.8 (0.2) | -0.8 to -1.8 (0.2) |
| Num. movies | 1,088 | 10,183 | 10,119 |
| Frames/movie | 50 fractions (1.02 $e^-/Å^2$/fraction) | 50 fractions (1.0 $e^-/Å^2$/fraction) | 50 fractions (1.0 $e^-/Å^2$/fraction) |
| Pixel size (Å/pixel) | 0.729 | 0.729 | 0.729 |
| Total dose ($e^-/Å^2$) | 51.13 | 51.13 | 50.47 |
| Dose rate ($e^-/Å^2/s$) | 11.65 | 11.65 | 11.49 |
| Exposure (s) | 4.39 | 4.39 | 4.39 |
| Map resolution (Å) | 3.2 | | 2.2 |
| dFSC half maps (0.143) | 3.4 (masked), 3.7 (unmasked) | | 2.2 (masked), 2.5 (unmasked) |
| dFSC model, (0.143/0.5) | 3.2/3.7 (masked), 3.2/4.0 (unmasked) | | 2.1/2.4 (masked), 2.1/2.7 (unmasked) |
| **Real-space refinement** | | | |
| Composition: | | | |
| Chains | 16 | | 20 |
| All/H atoms | 35307/17531 | | 41523/20000 |
| Protein residues | 2177 | | 2488 |
| DNA nucleotides | 33 | | 37 |
| ATP | 7 | | 8 |
| $Mg^{2+}$ | 7 | | - |
| $Ca^{2+}$ | - | | 15 |
| Waters | 6 | | 1251 |
| **Correlation coefficients** | | | |
| CC, mask | 0.71 | | 0.82 |
| CC, peaks | 0.56 | | 0.75 |
| CC, volume | 0.71 | | 0.81 |
| <CC>, ligands | 0.73 | | 0.53 |
| **Bonds (rmsd)** | | | |
| Lengths (Å) | 0.002 | | 0.006 |
| Angles (°) | 0.500 | | 0.606 |
| MolProbity score[2] | 0.85 | | 1.04 |
| Clash score | 1.27 | | 0.47 |
| **Ramachandran plot (%)** | | | |
| Outliers | 0.00 | | 0.00 |
| Allowed | 0.98 | | 2.40 |
| Favoured | 99.02 | | 97.60 |
| **ADP (B-factors)** | | | |
| Iso/aniso | 17776/0 | | 21523/0 |
| Protein | 48.06/185.88/124.94 | | 11.73/111.10/41.39 |
| Nucleotide | 49.18/166.10/92.54 | | 49.18/166.10/96.21 |
| Ligand | 103.94/146.24/119.06 | | 12.38/33.47/19.63 |
| Waters | 25.86/25.86/25.86 | | 30.00/164.88/74.41 |
