## Supplementary material for "The BRCA2 Tower domain is a nucleation scaffold for RAD51 filament assembly on dsDNA": Table S2

### Oligonucleotides for cloning and biochemistry

| Description | Sequence (5’-3’) | IDENTIFIER |
| --- | --- | --- |
| **Oligonucleotides for cloning** | | |
| Forward for DSS1 (codon optimised for Sf9); expression in insect cells | ggcgcggatccgccaccatgAGCGAAAAAAAACAGCCG | PL22 |
| Reverse for DSS1 (codon optimised for Sf9); expression in insect cells | agtacttctcgacaagcttaGCTGGTTTCCATTTTATAGC | PL23 |
| Forward for BRCA2$^{2471—2700}$ (codon optimised for Sf9); expression in insect cells | aaaacctgtacttccagggtACCAAATGTGAAGAAGAACC | PL12 |
| Reverse for BRCA2$^{2471—2700}$ (codon optimised for Sf9); expression in insect cells | tggtctcgctAATATTTGCGCTCAGGCTG | PL13 |
| Forward for BRCA2$^{2701—2950}$ (codon optimised for Sf9); expression in insect cells | cgcaaatattAGCGAGACCAGCAGCAATAAAAC | PL14 |
| Reverse for BRCA2$^{2701—2950}$ (codon optimised for Sf9); expression in insect cells | tttccatggcTTTACGAATCTCGAGCTGTATCTG | PL15 |
| Forward for BRCA2$^{2951—3418}$ (codon optimised for Sf9); expression in insect cells | gattcgtaaaGCCATGGAAAGCGCAGAAC | PL16 |
| Reverse for BRCA2$^{2951—3418}$ (codon optimised for Sf9); expression in insect cells | agtacttctcgacaagcttaAATATACTTTTTGGTGGTGATGGTATCC | PL17 |
| Forward for DSS1 (codon optimised for Sf9); expression in human cells | tggctagcgctgccaccatgagcgaaaaaaaacagccg | PL24 |
| Reverse for DSS1 (codon optimised for Sf9); expression in human cells | gccgctctagactcgactcagctggtttccattttatagc | PL25 |
| Forward for BRCA2$^{2471—3418}$; expression in human cells | agattggtggttctggtaccACAAAGTGTGAAGAAGAAC | PL6 |
| Reverse for BRCA2$^{2471—3418}$; expression in human cells | gccgctctagactcgactcaGATATATTTTTTAGTTGTAATTGTGTC | PL7 |
| Forward to delete 2844–2958 from BRCA2$^{2471—3418}$ (codon optimised for Sf9) | GAACAGGGTCTGAGCCGTGATGTTACCA | PL97 |
| Reverse to delete 2844–2958 from BRCA2$^{2471—3418}$ (codon optimised for Sf9) | TGGTAACATCACGGCTCAGACCCTGTTCATTACGAAAGATATACAGACCGCTG | PL99 |
| Forward to delete 3191–3418 from BRCA2$^{2471—3418}$ (codon optimised for Sf9) | CACCACCACCACCACCACTAAGCTTGTCGAGAAGTACTA | PL100 |
| Reverse to delete 3191–3418 from BRCA2$^{2471—3418}$ (codon optimised for Sf9) | TCTCGACAAGCTTAGTGGTGGTGGTGGTGGTGTTTCGGGTCATTTGCATGCAGAATA | PL101 |
| **Oligonucleotides for EMSA and biochemistry** | | |
| 10 nucleotide 3’ overhang | ACTGAGTGACTGTGATTTTTTTTTT | oPL1 |
| 20 nucleotide 3’ overhang | ACTGAGTGACTGTGATTTTTTTTTTTTTTTTTTTT | oPL3 |
| 30 nucleotide 3’ overhang | ACTGAGTGACTGTGATTTTTTTTTTTTTTTTTTTTTTTTTTTTTT | oPL5 |
| 15 bp double-stranded DNA (strand 1) | ACTGAGTGACTGTGA | oPL6 |
| 15 bp double-stranded DNA (strand 2) | TGACTCACTGACACT | oPL7 |
| 30 nucleotide 3’ single-stranded DNA | TTTTTTTTTTTTTTTTTTTTTTTTTTTTTTTTTTT | oPL8 |
| 10 nucleotide 5’ overhang | TTTTTTTTTTACTGAGTGACTGTGA | oPL11 |
| 20 nucleotide 5’ overhang | TTTTTTTTTTTTTTTTTTTTACTGAGTGACTGTGA | oPL13 |
| 30 nucleotide 5’ overhang | TTTTTTTTTTTTTTTTTTTTTTTTTTTTTTACTGAGTGACTGTGA | oPL14 |
| 15 bp double-stranded DNA (strand 2), 3’-Alexa Fluor 488 labelled | TGACTCACTGACACT-/5Alex488N/ | oPL9 |
| 15 bp double-stranded DNA (strand 2), 5’-Alexa Fluor 488 labelled | /5Alex488N/-TGACTCACTGACACT | oPL10 |
| **Plasmids** | | |
| MBP-BRC4-RAD51 | | LP104 |
| pLIB: DSS1 (codon optimised for Sf9) | | pPL8 |
| pLIB: BRCA2$^{2471—3418}$-6HIS (codon optimised for Sf9) | | pPL14 |
| pLIB: BRCA2$^{2471—3418\Delta Tower}$-6HIS Δ2844—2958 (codon optimised for Sf9) | | pPL41 |
| pLIB: BRCA2$^{2471—3190\Delta C}$-6HIS Δ3191—3418 (codon optimised for Sf9) | | pPL42 |
| pcDNA3.1: DSS1 (codon optimised for Sf9) | | pPL10 |

| Description | Sequence (5’-3’) | IDENTIFIER |
| --- | --- | --- |
| pcDNA3.1: SS-SUMO-BRCA2$^{2471-3418}$ | | pPL29 |
| pGEX6: GST-CDK2 | | |
| pET-Duet1: Cyclin A$^{171-432}$–6HIS | | |
| pET-Duet1: Cyclin E$^{96-386}$–6HIS | | |
| **Synthetic gene sequences** | | |
| BRCA2$^{2471-3418}$ (codon optimised for Sf9) | ATGACCAAATGTGAAGAAGAACCGCTGGATCTGATTACCAGCCTGCA<br>GAATGCACGTGATATTCAGGATATGCGCATCAAAAAGAAACAGCGTCA<br>GCGTGTTTTTCCGCAGCCTGGTAGCCTGTATCTGGCAAAAACCAGCA<br>CACTGCCTCGTATTAGCCTGAAAGCAGCAGTTGGTGGTCAGGTTCCG<br>AGCGCATGTAGCCATAAACAGCTGTATACCTATGGTGTTAGCAAACAC<br>TGCATCAAGATCAATAGCAAAAACGCAGAAAGCTTCCAGTTTCACACC<br>GAAGATTATTTTGGCAAAGAAAGCCTGTGGACCGGTAAAGGTATTCAG<br>CTGGCAGATGGTGGTTGGCTGATTCCGAGCAATGATGGTAAAGCAGG<br>TAAAGAAGAATTTTATCGCGCACTGTGTGATACACCGGGTGTTGATCC<br>GAAACTGATTAGCCGTATTTGGGTGTATAATCACTATCGCTGGATTATCT<br>GGAAACTGGCAGCAATGGAATGTGCATTTCCGAAAGAATTTGCCAATC<br>GTTGTCTGAGTCCGGAACGTGTTCTGCTGCAGCTGAAATATCGTTATG<br>ATACCGAAATTGATCGTAGCCGTCGTAGCGCAATTAAGAAAATTATGGA<br>ACGTGATGATACCGCAGCAAAAACCCTGGTTCTGTGTGTTAGCGATAT<br>TATCAGCCTGAGCGCAAATATTAGCGAGACCAGCAGCAATAAAACCA<br>GCTCAGCAGATACCCAGAAAGTGGCAATTATTGAACTGACCGATGGTT<br>GGTATGCAGTTAAAGCACAGCTGGATCCGCCTCTGCTGGCAGTTCTG<br>AAAAATGGTCGTCTGACCGTTGGTCAGAAAATCATTCTGCATGGTGCA<br>GAACTGGTTGGTAGTCCGGATGCATGTACACCGCTGGAAGCACCGG<br>AAAGCCTGATGCTGAAAATTAGCGCCAATAGCACCCGTCCGGCACGT<br>TGGTATACAAAACTGGGTTTCTTTCCGGATCCGCGTCCGTTTCCGCT<br>GCCGCTGAGCAGCCTGTTTAGTGATGGTGGTAATGTTGGTTGCGTGG<br>ATGTTATTATTCAGCGTGCATATCCGATTCAGTGGATGGAAAAGACCAG<br>CAGCGGTCTGTATATCTTTCGTAATGAACGCGAAGAAGAAAAAGAGG<br>CAGCCAAATACGTTGAAGCACAGCAGAAACGTCTGGAAGCCCTGTTT<br>ACCAAAATTCAAGAGGAATTTGAAGAACACGAAGAAAACACCACCAA<br>ACCGTATCTGCCGAGCCGTGCACTGACCCGTCAGCAGGTTCGTGCA<br>CTGCAGGATGGTGCCGAGCTGTATGAAGCAGTTAAAAATGCAGCAGA<br>TCCGGCATATCTGGAAGGTTATTTTAGCGAAGAACAGCTGCGTGCCC<br>TGAATAATCATCGTCAGATGCTGAATGATAAAAAGCAGGCACAGATACA<br>GCTCGAGATTCGTAAAGCCATGGAAAGCGCAGAACAGAAAGAACAG<br>GGTCTGAGCCGTGATGTTACCACCGTTTGGAAACTGCGTATTGTTAGC<br>TATAGCAAGAAAGAAAAGGATAGCGTGATTCTGAGCATTTGGCGTCCG<br>AGCAGTGATCTGTATAGCCTGCTGACCGAAGGTAAACGTTATCGTATTT<br>ATCATCTGGCAACCAGCAAAAGCAAATCAAAAAGCGAACGTGCAAATA<br>TTCAGTTAGCAGCAACCAAAAAGACCCAGTATCAGCAGCTGCCGGTT<br>AGTGATGAAATCCTGTTTCAGATTTATCAGCCACGTGAACCTCTGCAC<br>TTTAGCAAATTTCTGGATCCGGATTTTCAGCCGAGCTGCAGCGAAGTT<br>GATCTGATTGGTTTTGTTGTGAGCGTTGTTAAGAAAACCGGTCTGGCA<br>CCGTTTGTTTATCTGAGTGATGAATGTTATAATCTGCTGGCCATCAAGT<br>TTTGGATCGATCTGAATGAGGATATCATCAAACCGCATATGCTGATTGC<br>AGCAAGCAATCTGCAGTGGCGTCCGGAAAGCAAAAGCGGTCTGCTG<br>ACCCTGTTTGCAGGTGATTTTAGCGTTTTTAGCGCAAGCCCGAAAGA<br>AGGTCATTTTCAAGAAACCTTCAACAAAATGAAAAACACCGTCGAGAA<br>CATCGATATCCTGTGTAATGAAGCCGAAAACAAACTGATGCATATTCTG<br>CATGCAAATGACCCGAAATGGTCAACCCCGACCAAAGATTGTACCAG<br>CGGTCCGTATACCGCACAGATTATTCCAGGCACCGGTAATAAACTGCT<br>GATGAGCAGCCCGAATTGCGAAATCTATTATCAGAGTCCGCTGAGCC<br>TGTGTATGGCAAAACGTAAAAGCGTTAGCACACCGGTTAGCGCACAG<br>ATGACCAGCAAAAGCTGTAAAGGTGAAAAAGAAATCGACGACCAGAA<br>AAACTGCAAAAAGCGTCGTGCACTGGATTTTCTGAGCCGTCTGCCG<br>CTGCCTCCGCCTGTTAGCCCGATTTGTACCTTTGTTAGTCCGGCAGC<br>ACAGAAAGCATTTCAGCCTCCGCGTAGCTGTGGCACCAAATATGAAA<br>CCCCGATTAAAAAGAAAGAGCTGAATAGTCCGCAGATGACGCCGTTT<br>AAAAAGTTTAATGAAATCAGCCTGCTGGAAAGCAATAGCATTGCAGAT<br>GAAGAACTGGCACTGATTAATACCCAGGCACTGCTGAGCGGTAGCAC<br>CGGTGAAAAACAGTTTATTTCAGTTAGCGAAAGCACCCGTACCGCAC<br>CGACCAGCAGCGAAGATTATCTGCGTCTGAAACGTCGTTGTACCACC<br>AGTCTGATTAAAGAACAAGAAAGCAGCCAGGCAAGCACCGAAGAATG<br>TGAAAAGAATAAACAGGATACCATCACCACCAAAAAGTATATT | |
| DSS1 (codon optimised for Sf9) | ATGAGCGAAAAAAAACAGCCGGTGGATCTGGGCCTGCTGGAAGAAG<br>ATGATGAATTTGAAGAATTTCCGGCGGAAGATTGGGCGGGCCTGGAT<br>GAAGATGAAGATGCGCATGTGTGGGAAGATAACTGGGATGATGATAAC<br>GTGGAAGATGATTTTAGCAACCAGCTGCGCGCGGAACTGGAAAAACA<br>TGGCTATAAAATGGAAACCAGCTAA | |
