## Supplementary material for "The BRCA2 Tower domain is a nucleation scaffold for RAD51 filament assembly on dsDNA": Figures S1-8

### Figure S1. Biochemical characterisation of $BRCA2^{DBDC}$ purified from insect and human cells

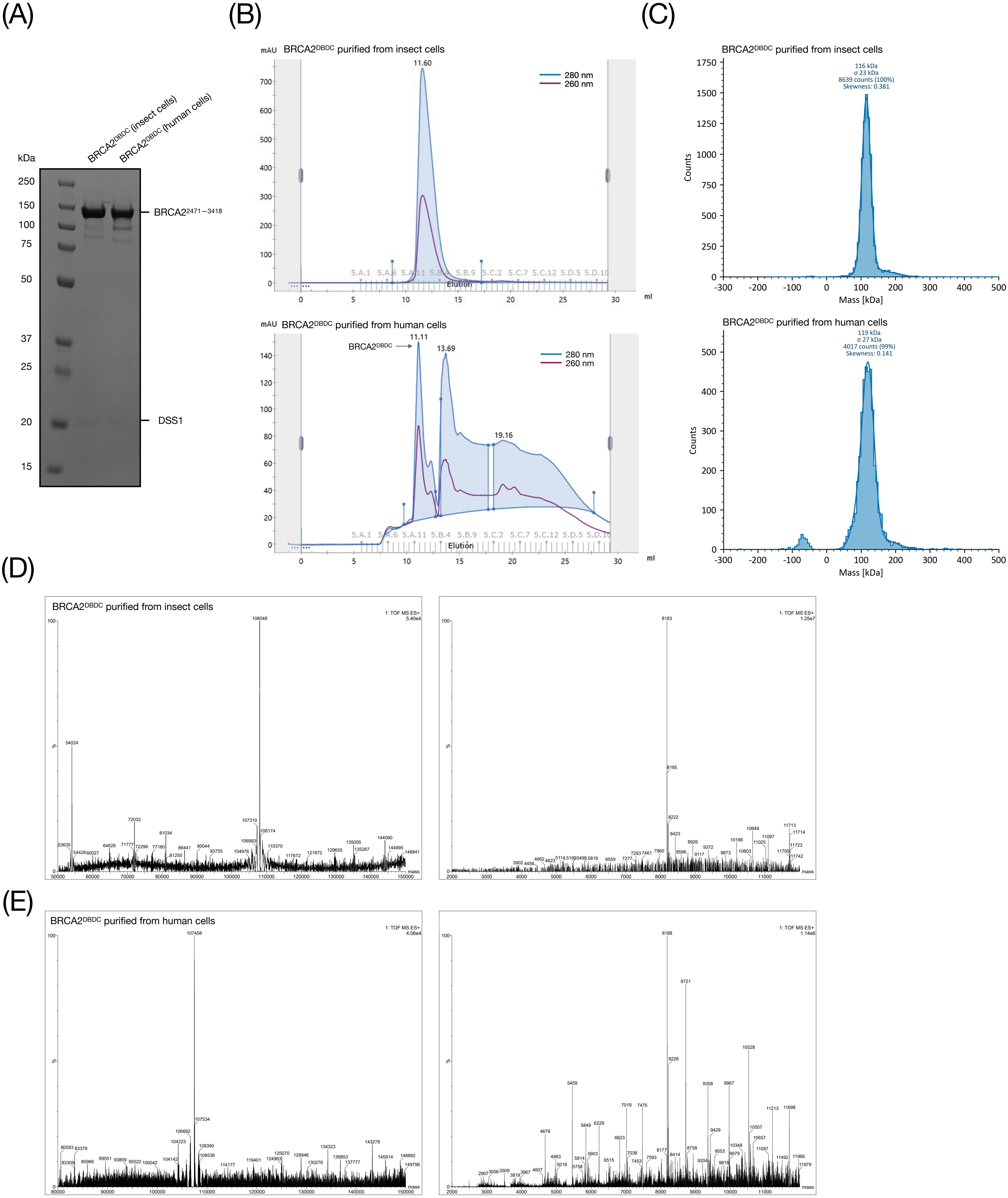


(F)

| Protein ID | Score | Coverage | Unique Peptides | Peptides | PSMs | Area |
| --- | --- | --- | --- | --- | --- | --- |
| Proteasome Complex Subunit SEM1 (DSS1) | 30.83 | 76.81% | 8 | 8 | 8 | 1.067E+08 |

DSS1 MSEKKQPVDLG LLEEDDEFEE FPAEDWAGLD EDEDAHVWED NWDDDNVEDD FSNQLRAELE KHGYKMETS

### Figure S2. Glycerol gradient sedimentation analysis of $BRCA2^{DBDC}$, RAD51 and DNA

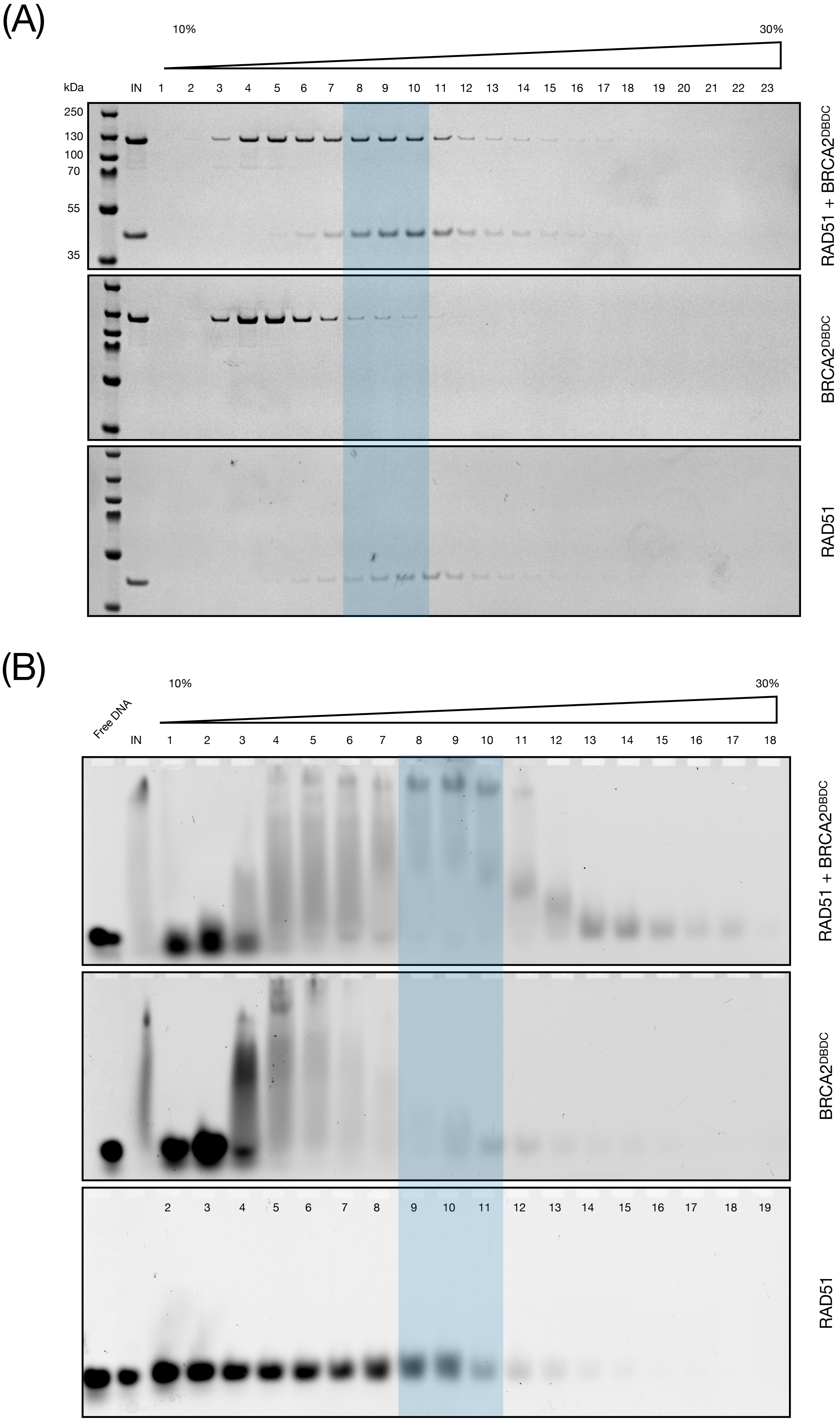

### Figure S3. RAD51 structure depends on buffer composition

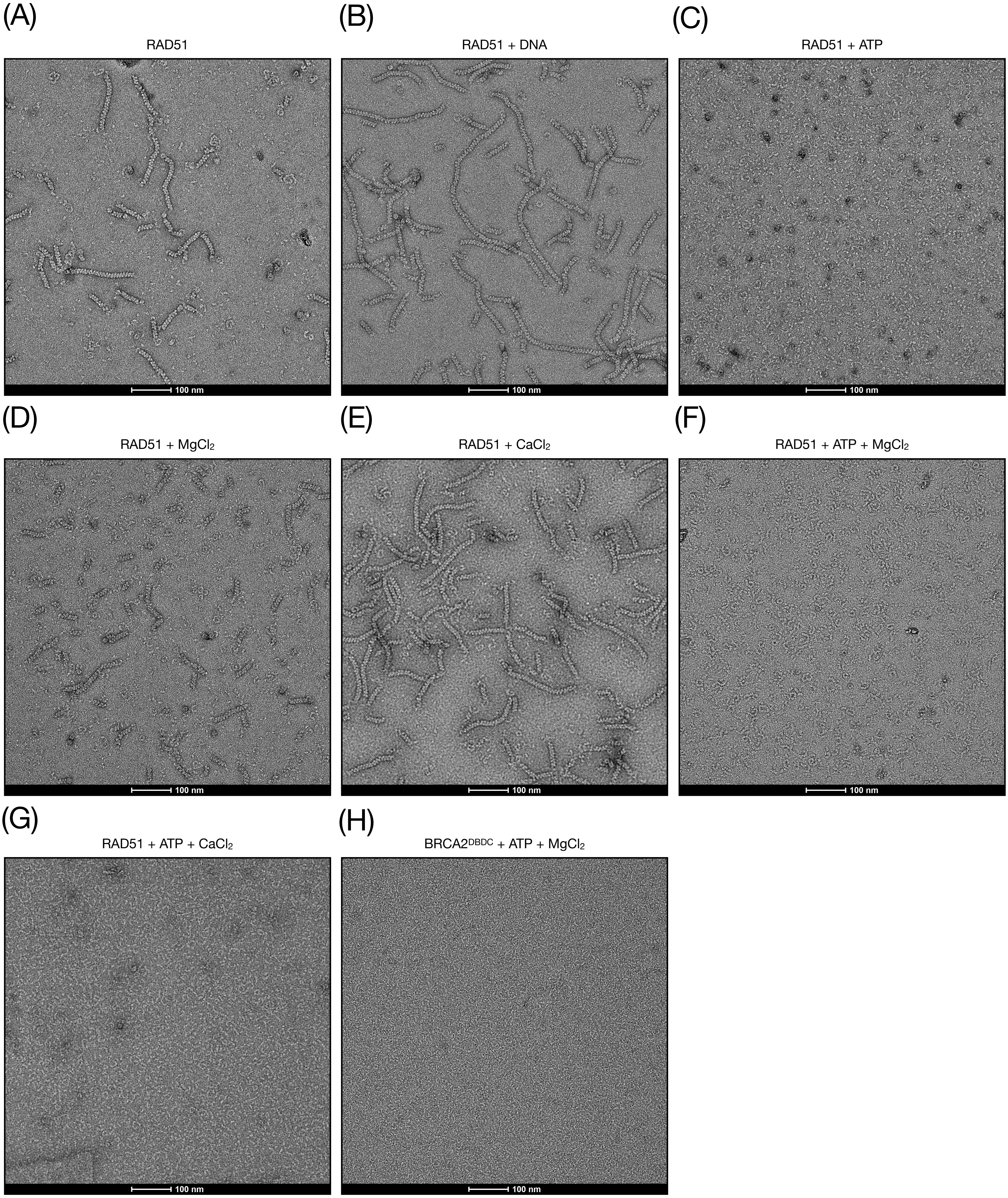

### Figure S4. $BRCA2^{DBDC}$ promotes assembly of RAD51 filaments

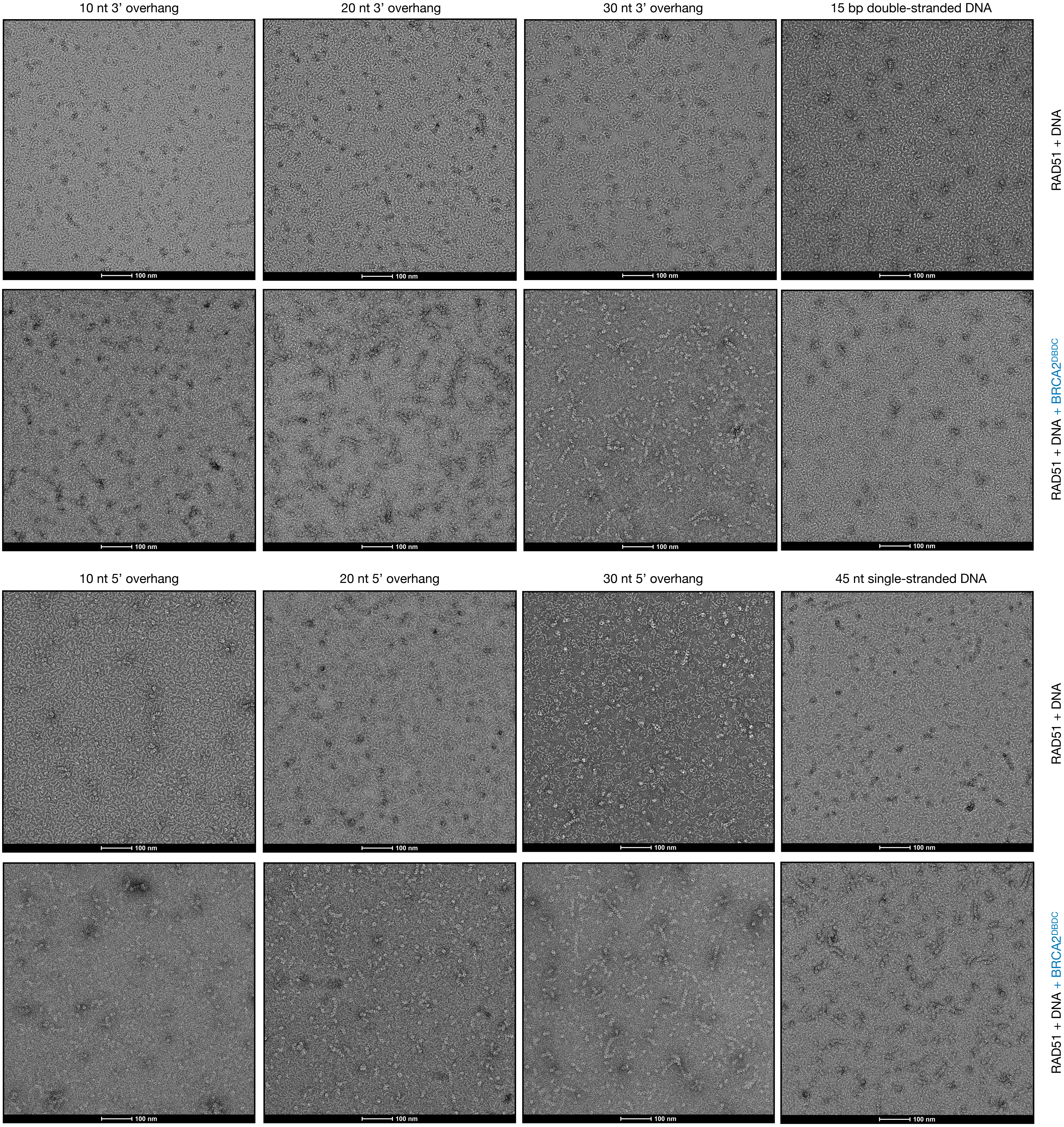

### Figure S5. Cryo-EM processing workflow for Krios datasets

(A)

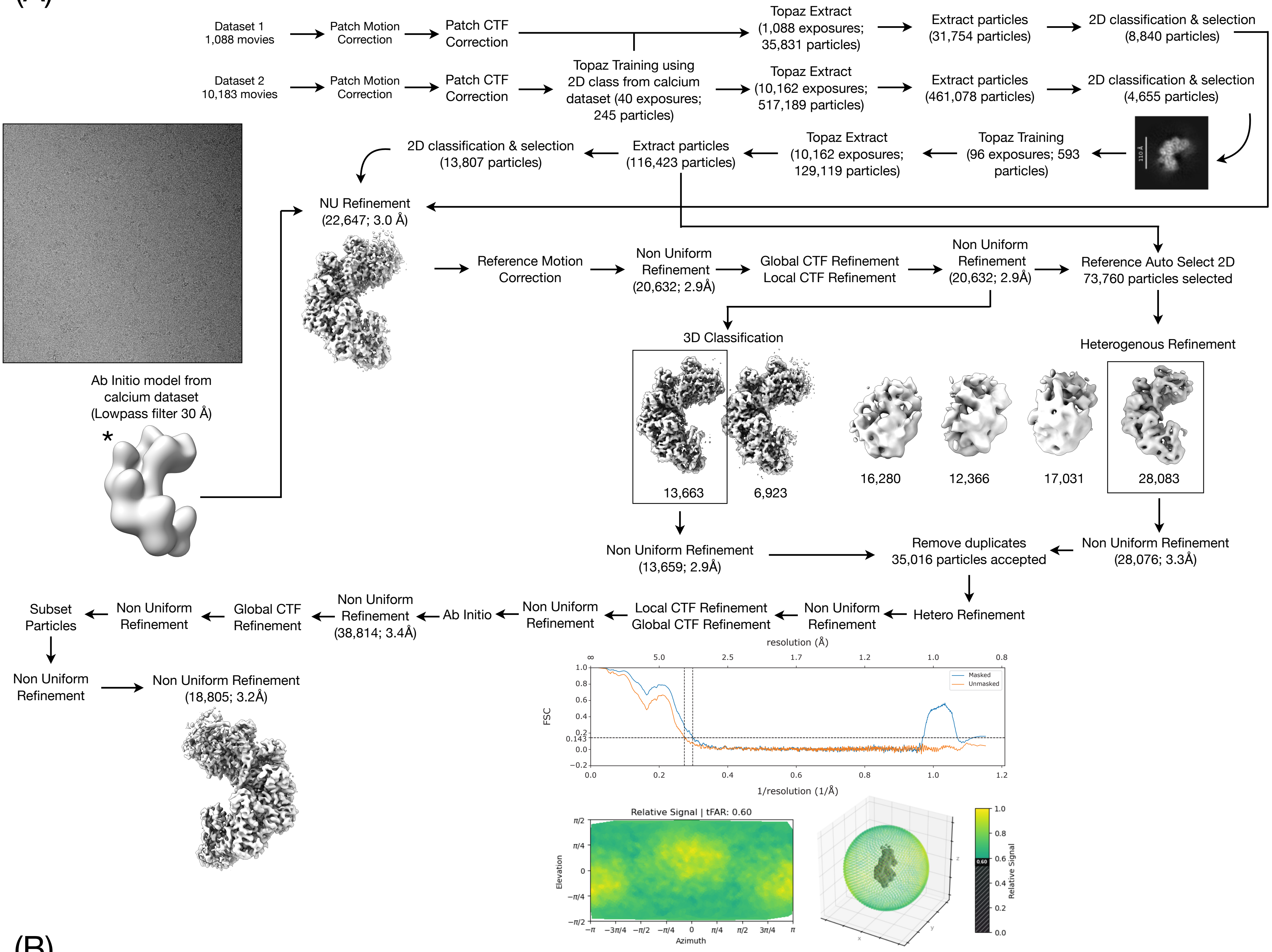


(B)

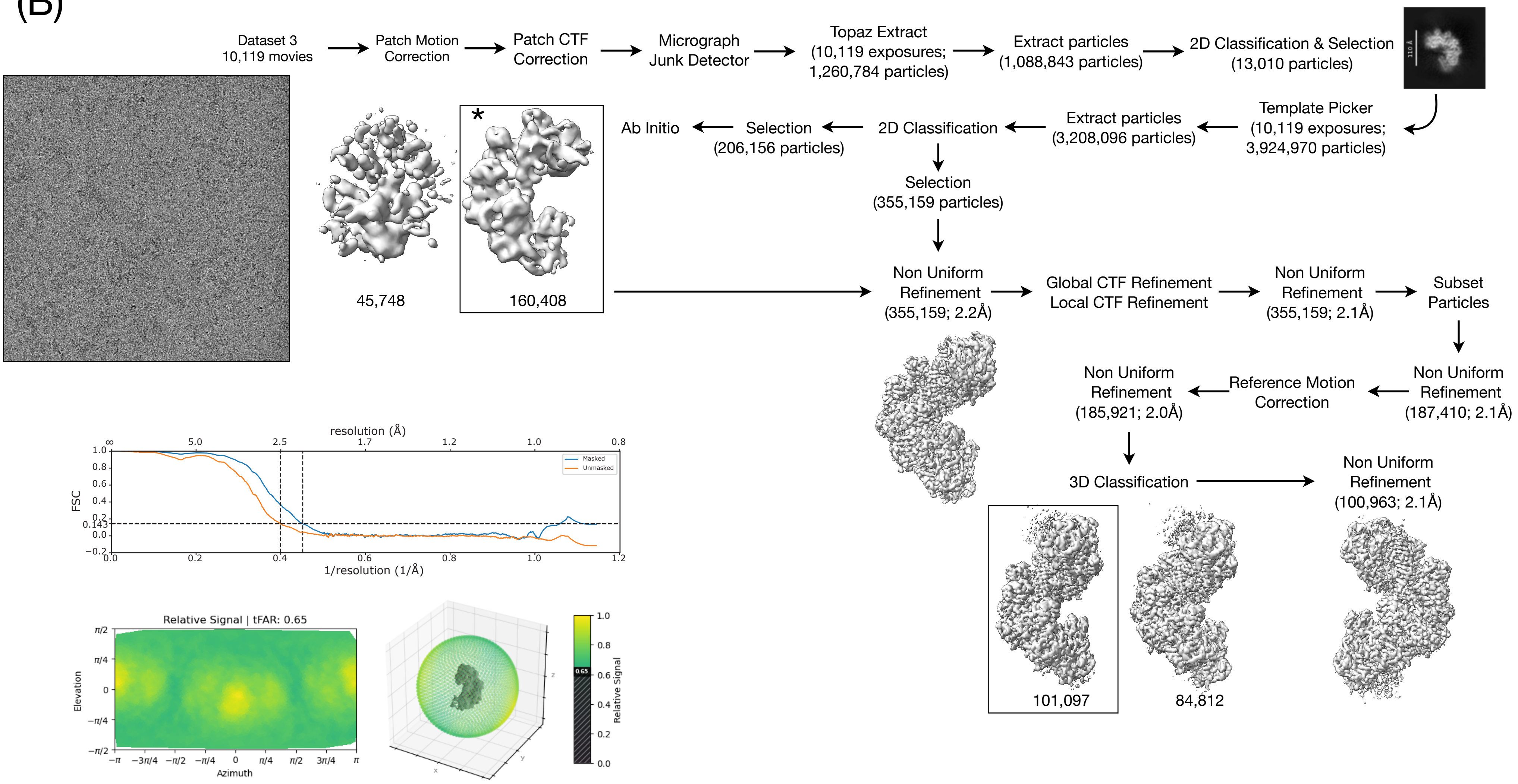

### Figure S6. Biochemical characterisation of $BRCA2^{DBDC}\Delta Tower$ and $BRCA2^{DBDC}\Delta C$

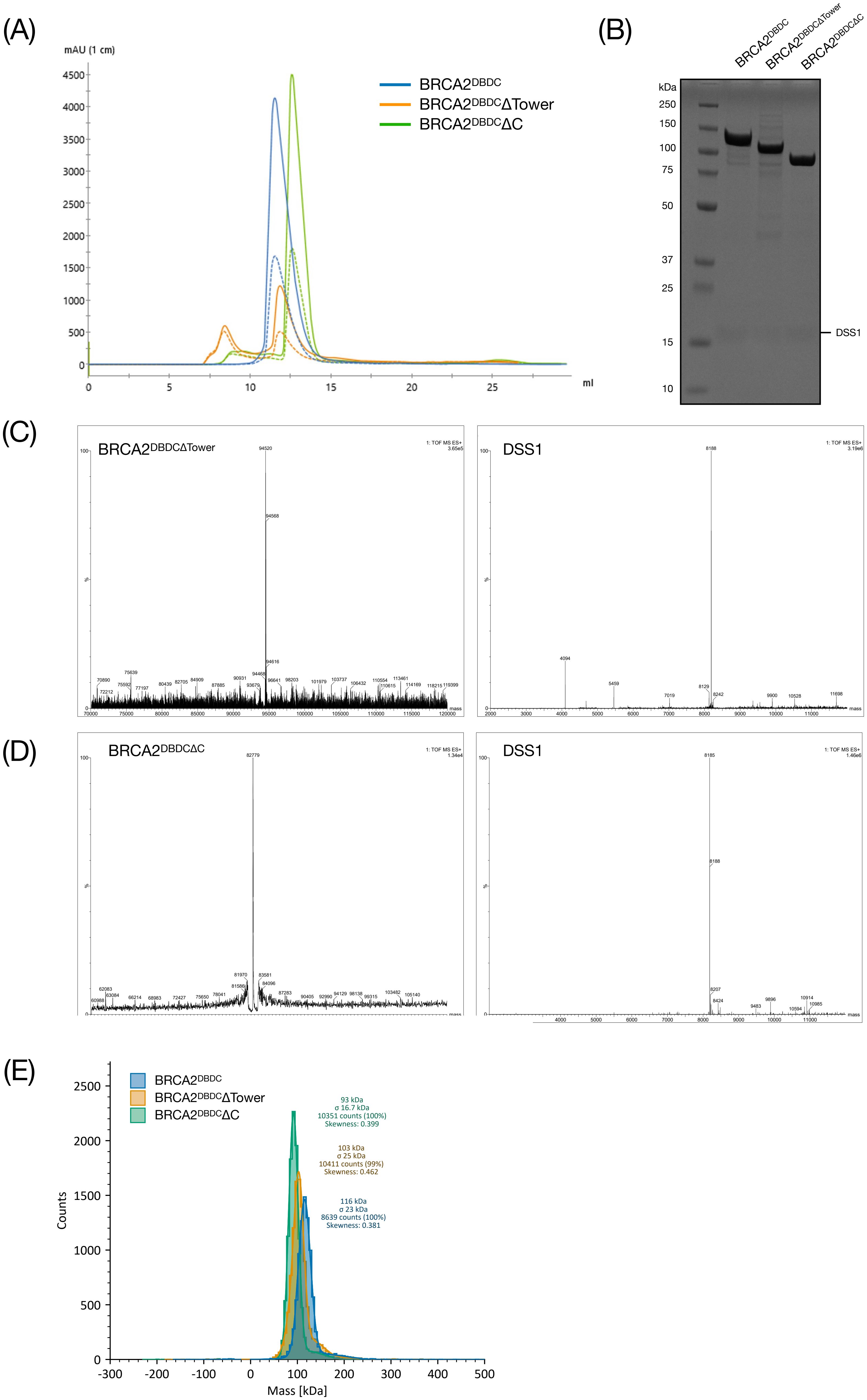

### Figure S7. CDK2/cyclin A and CDK2/cyclin E phosphorylate the C-terminal region of BRCA2

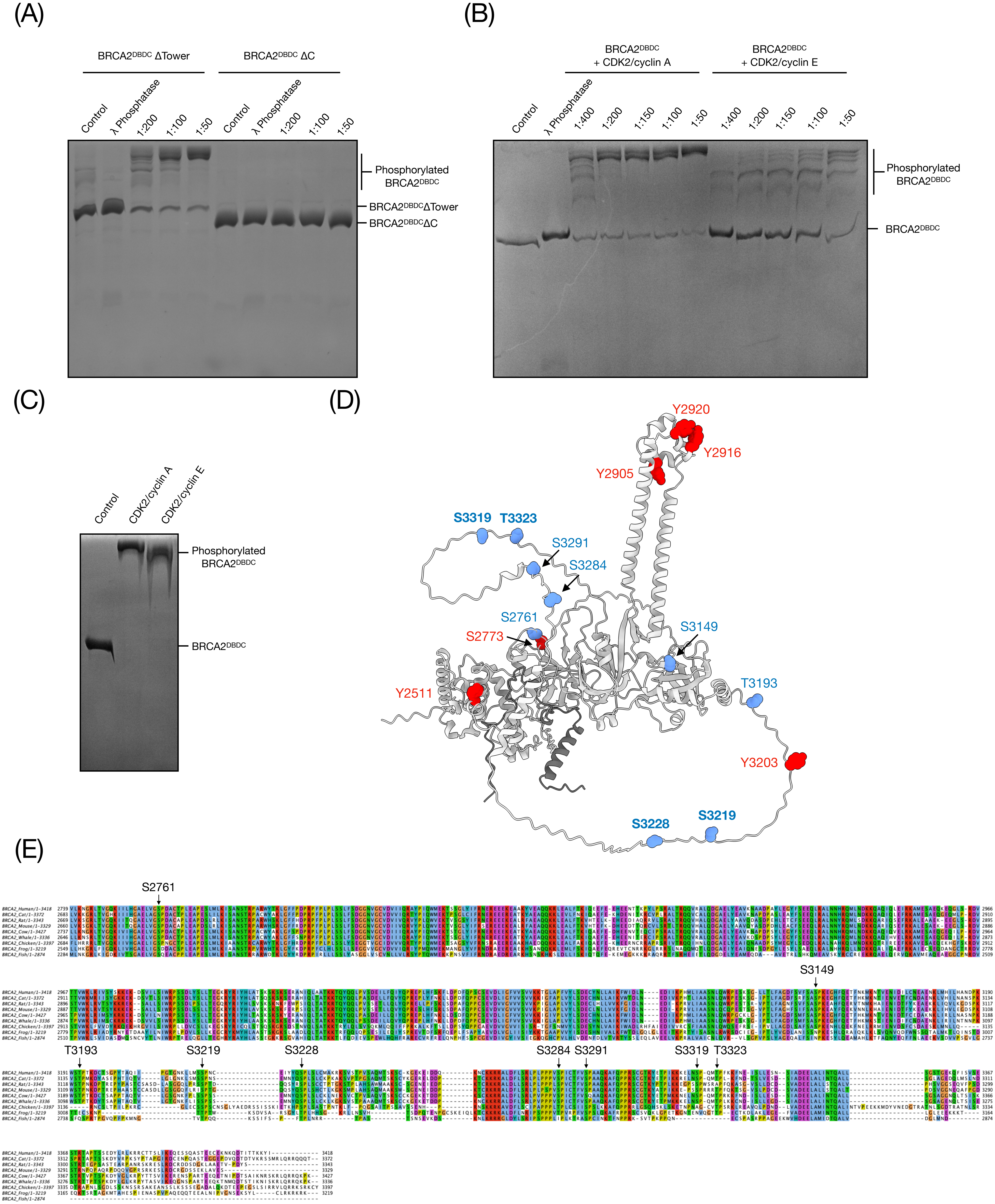

### Figure S8. Quantification of BRCA2 phosphosites identified by mass spectrometry

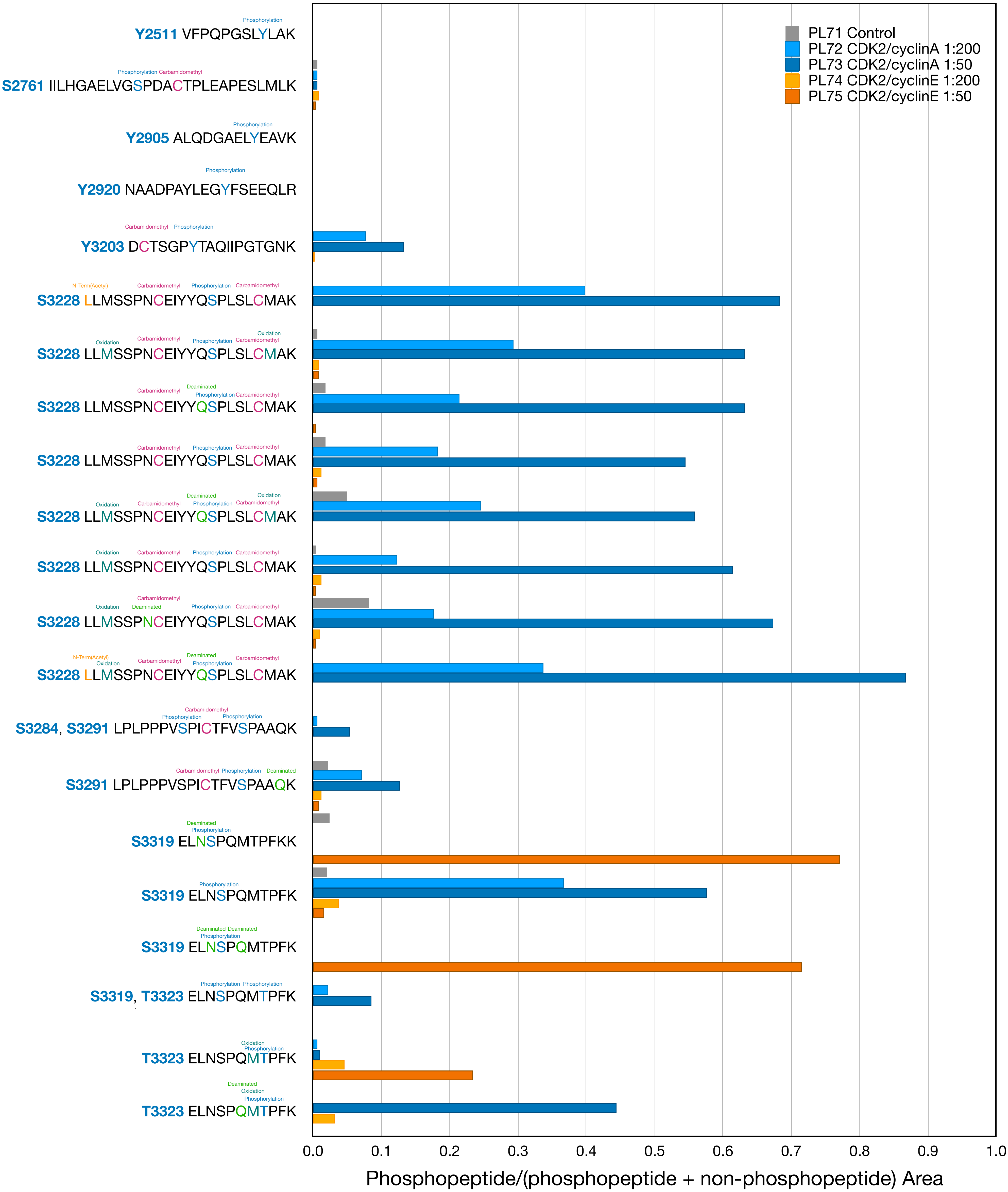
